# Glial chromatin alterations during traumatic brain injury contribute to neurodegeneration

**DOI:** 10.64898/2026.12.01.770602

**Authors:** Zhecheng Jin, Oksana Shcherbakova, China N. Byrns, Alexandra E. Perlegos, Nancy M. Bonini

**Author notes:** Hospital of the University of Pennsylvania, Philadelphia, PA 19104, USA. Department of Regenerative Medicine, Genentech, Inc, South San Francisco, CA 94080, USA.

## Abstract

Traumatic brain injury (TBI) accelerates neurodegeneration and brain aging. How early injury contributes to detrimental consequences on the brain is under much investigation. Using a *Drosophila* model, we report a mechanism in glia mediated by the JAK/STAT pathway that plays a dual role in the acute response to the injury and in the chronic outcome of brain degeneration. Upon TBI, glial JAK/STAT pathway acutely triggers multiple protective cellular responses and enhances animal lifespan post injury in the short-term by activating transcriptional targets. On the other hand, this pathway leads to reduced HP1a in glia, suggesting a loss of heterochromatin. Loss of glial HP1a promotes activation of transposable elements (TEs), as well as heterochromatin-embedded genes. Upregulation of TEs in glia reduces lifespan, activates immune pathways and causes brain degeneration. Treatment with a reverse transcriptase inhibitor (RTI) partially rescues lifespan after TBI. Overall, these results underscore the role of glia as a double-edged sword in brain aging and injury: to acutely mount a protective response to injury, but to chronically promote pathways that lead to brain degeneration.

## Introduction

Traumatic brain injury (TBI) is a major risk factor associated with early onset of neurodegenerative disorders (Brett et al., 2022; Smith et al., 2013). While caused by external mechanical forces to the head, the pathological consequence of TBI can be broadly categorized into two phases - primary and secondary injury (Graham & Sharp, 2019). The primary injury initiates acutely after the injury and often causes structural damage to the brain, whereas the secondary injury can persist for a long period of time and lead to neurodegeneration. The mechanisms by which the early injury responses contribute to chronic detrimental outcomes are of much interest.

To investigate the molecular consequences of TBI, we have established a *Drosophila* closed-head TBI (dTBI) model based on a piezoelectric actuator that enables a reproducible and head-specific injury (Saikumar et al., 2021). The dTBI model recapitulates key phenotypic features of mammalian TBI models and human TBI patients, including lifespan reduction, motor and memory deficits, and progressive brain degeneration (Saikumar et al., 2020). In the fly brain, dTBI induces distinct cellular responses in different cell types. Glial cells undergo acute morphological and functional alterations, whereas neurons develop chronic impairments associated with memory deficits (Saikumar et al., 2020; Saikumar & Bonini, 2021). Although transient cellular pathways triggered by TBI, such as antioxidant responses, proteasome responses and heat shock responses, are protective, how these processes are temporally regulated in a cell-specific manner remains unclear.

The transcription factor AP-1 is a key regulator of glial responses to dTBI (Byrns et al., 2021). Acute activation of AP-1 promotes protective processes that facilitate recovery. However, sustained activation of this pathway in glia affects animal health and drives tau pathology. During natural aging, AP-1 contributes to glial senescence, induces lipid droplet accumulation in non-senescent glia, and promotes chronic tissue decline (Byrns et al., 2024). These findings underscore the role of glia as a double-edged sword in mounting both acute protective responses while also promoting chronic adverse effects. Additional pathways activated following TBI that may contribute to long-term pathological outcomes remain to be defined.

One pathway implicated in TBI pathology is the Janus kinase/signal transducer and activator of transcription (JAK/STAT) pathway, which regulates diverse processes in *Drosophila* including stress responses, proliferation and tissue homeostasis (X. Hu et al., 2021; Swanson, Trujillo, et al., 2020). Although JAK/STAT signaling has been extensively characterized in diverse developmental and immune contexts, its cell-type specific roles in the adult brain remain incompletely understood. Canonically, JAK/STAT signaling activates transcriptional targets within euchromatin (Amoyel & Bach, 2012a). Accumulating evidence, however, indicates that the JAK/STAT pathway can also influence stability of heterochromatin (Shi et al., 2006, 2008). Within the nucleus, a pool of unphosphorylated Stat92E (*Drosophila* STAT, dSTAT) localizes to heterochromatin where it interacts with and stabilizes heterochromatin protein 1a (HP1a). Upon JAK/STAT activation, Stat92E becomes phosphorylated and translocates to euchromatin to activate canonical target genes (W. X. Li, 2008).

Heterochromatin is transcriptionally repressed and cytologically condensed chromatin (Allshire & Madhani, 2018). It is enriched for repetitive sequences such as transposable elements (TEs), telomeric DNA and satellite repeats. HP1a, together with histone H3 lysine 9 di- and tri-methylation (H3K9me2/3) are hallmarks of heterochromatin and mediate gene silencing (Bell et al., 2023). Progressive disruption of heterochromatin occurs with aging (Larson et al., 2012a; Wood et al., 2010) and neurodegenerative conditions (Frost et al., 2014). Consistent with this, TE activation has been reported in aged *Drosophila* brains (Jiang et al., 2013; W. Li et al., 2013; Wood et al., 2016; Yang et al., 2022) and in *Drosophila* models for human neurodegenerative diseases including Alzheimer’s disease (AD) (Ochoa et al., 2023; Sun et al., 2018), amyotrophic lateral sclerosis (ALS) (Chang & Dubnau, 2019, 2023; Krug et al., 2017; W. Li et al., 2012), and Huntington’s disease (HD) (Casale et al., 2022). Yet, it is still unclear whether heterochromatin is impacted in brains with TBI injury.

Here, we identify a glial-specific response to TBI mediated by the JAK/STAT pathway. Activation of JAK/STAT signaling in glia induces protective transcriptional programs that ensure animal viability, but also leads to a reduction of HP1a. This chromatin alteration is associated with TE dysregulation and activation of immune pathways. We further show that upregulation of the *gypsy* TE in glia promotes brain degeneration. Together, these findings demonstrate how injury-induced JAK/STAT signaling in glia both promotes acute protective transcriptional responses, while also driving loss of HP1a which compromises brain integrity.

## Results

### TBI upregulates JAK/STAT components and targets

We identified a transcriptional response to dTBI mediated by glial AP-1 which contributes to early recovery (Byrns et al., 2021). To extend understanding, we performed a transcriptomic analysis on *Drosophila* heads with or without glial AP-1 blockade by upregulating glial *puckered*, a negative regulator of AP-1 (Martin-Blanco et al., 1998) (**Fig. 1A**). In total, 1507 transcripts were upregulated in heads with severe TBI compared to sham injury, when glial AP-1 was blocked (**SFig. 1A-E**). This indicates that additional pathways appear activated in parallel or upstream of AP-1. Principal component analysis (PCA) showed that the PC1 axis separated samples of severe TBI versus sham injury (**Fig. 1B**). Among the top loading genes was *Socs36E* (**Fig. 1C**), a known transcriptional target of the JAK/STAT pathway (Callus & Mathey-Prevot, 2002), implicating the role of JAK/STAT signaling in the injury response. Consistent with this, transcriptomic profiling of wild-type (*w^1118^*) *Drosophila* brains at 1hr, 1d and 10d post-injury showed upregulation of JAK/STAT ligands (*upd1*, *upd2*, *upd3*) and target genes (*Socs36E*, *vir-1*, *zfh1*) (**Fig. 1D, E; SFig. 1F-I**). Together, these results suggested that the JAK/STAT pathway is activated following TBI across both acute and chronic phases.

**Figure 1.**
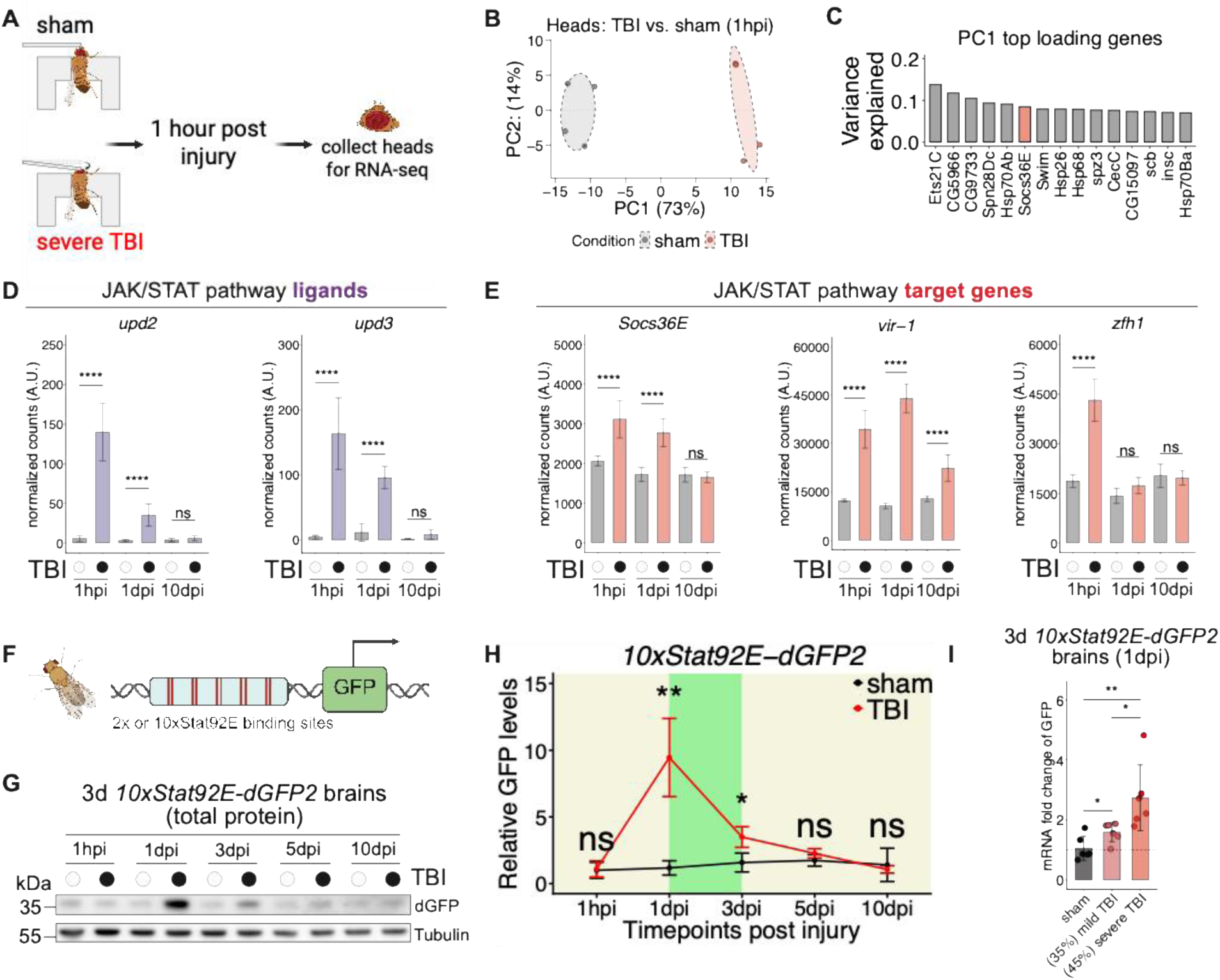
TBI upregulates JAK/STAT components and target genes in the brain. A. Schematic overview of the RNA-seq workflow for transcriptional profiling of *Drosophila* heads in response to dTBI. Male *repo*GS>UAS-*puckered* flies (treated with vehicle) were subjected to sham or severe dTBI injury. Heads were collected at 1hr post-injury (hpi) for transcriptomic analysis in four biological replicates. n = 20 heads/replicate for each sample; n = 4 biological replicates/condition. Figures created with BioRender. B. Principal component analysis of RNA-seq samples collected from *Drosophila* heads 1hr post sham or severe dTBI injury, as illustrated in Fig. 1A. Each point represents one biological replicate. C. Bar plot of PC1 loadings. Among these, *Socs36E*, a transcriptional target of JAK/STAT pathway, was one of the top loading genes for PC1 axis in PCA analysis. D. Normalized RNA-seq read counts of JAK/STAT ligands (*upd1*, *upd2*, *upd3*) that are upregulated post dTBI in *Drosophila* brains. \*\*\*\**p* < 0.0001, ns not significant. Statistical analysis from RNA-seq differential expression analysis. For *upd2* read counts, from left to right comparisons: *p* = 1.89E-18, *p* = 1.62E-08, ns not significant. For *upd3* read counts, from left to right comparisons: *p* = 1.54E-12, *p* = 8.74E-07, ns not significant. E. Normalized RNA-seq read counts of JAK/STAT transcriptional target genes (*Socs36E, vir-1, zfh1*) that are upregulated post dTBI in *Drosophila* brains. \*\*\*\**p* < 0.0001, ns not significant. Statistical analysis from RNA-seq differential expression analysis. For *Socs36E* read counts, from left to right comparisons: *p* = 8.95E-06, *p* = 8.93E-08, ns not significant. For *vir-1* read counts, from left to right comparisons: *p* = 1.98E-30, *p* = 1.53E-56, *p* = 2.76E-07. For *zfh1* read counts, from left to right comparisons: *p* = 1.26E-13, ns not significant. F. Schematic of JAK/STAT reporter transgenic flies used to assess pathway activity *in vivo*. GFP expression in the reporter is driven by two or ten Stat92E binding sites, respectively. G. Immunoblot of GFP protein levels in *10xStat92E-dGFP2 Drosophila* brains dissected at 1hr, 1d, 3d, 5d, and 10d post sham or dTBI injury. n = 10 brains/biological replicate; n = 3 biological replicates/condition. H. Quantification of Fig. 1G. Each point represents one biological replicate (10 brains); n = 3 biological replicates/condition. \*\**p* < 0.01, \**p* < 0.05, ns not significant. Unpaired two-tailed Student’s t-test. From left to right comparisons: *p* = 0.0014, *p* = 0.0106. I. Relative expression of GFP mRNA levels measured by RT-qPCR in *10xStat92E-dGFP2* brains dissected 1 day after sham, mild dTBI (35% head compression), and severe dTBI (45% head compression). Each point represents one biological replicate (15 brains); n = 6 biological replicates/condition. \*\**p* < 0.01, \**p* < 0.05. One-way ANOVA with Tukey’s test, *p* = 0.0026.

### JAK/STAT pathway is acutely activated upon TBI

To confirm activation of JAK/STAT, we used two *in vivo* reporter lines (*2xStat92E-GFP6-1* and *10xStat92E-dGFP2*) (Bach et al., 2007) to examine the temporal dynamics upon injury. The *2xStat92E-GFP6-1* reporter expresses GFP under the control of two Stat92E binding motifs, whereas *10xStat92E-dGFP2* reporter expresses degron-tagged GFP under ten Stat92E binding motifs and therefore has improved temporal resolution due to rapid protein turnover (**Fig. 1F**). Western immunoblotting analysis for GFP in *10xStat92E-dGFP2* brains following TBI highlighted acute activation of JAK/STAT signaling upon TBI, peaking at 1d post-injury (dpi) and returning to baseline by 3dpi **(Fig. 1G, H).** Consistent with a relatively slower turnover rate, the *2xStat92E-GFP6-1* reporter exhibited a delayed peak at 3dpi, with signaling attenuated by 5dpi **(SFig. 2A-C)**. Quantification of GFP transcript levels in *10xStat92E-GFP2* fly brain by RT-qPCR under sham, mild TBI (35% head compression) and severe TBI (45% head compression) showed an approximately 1.5-fold increase following mild TBI and > 3-fold following severe TBI (**Fig. 1I**), indicating that JAK/STAT activation is severity-dependent. Analysis of the *2xStat92E-GFP6-1* reporter showed a similar trend, albeit with reduced temporal resolution (**SFig. 2A**).

### JAK/STAT pathway activation upon TBI shows glial specificity

Neurons and glia constitute the two major cell types in the *Drosophila* brain, with neurons comprising the ∼90% and glia accounting for ∼10% of cells (Freeman, 2015; Raji & Potter, 2021) (**Fig. 2A)**. To pursue cellular resolution of pathway activation, we examined JAK/STAT reporter activity after cell-type specific knockdown of *Stat92E* using drug-inducible GAL4/UAS (GeneSwitch, GS) drivers (Osterwalder et al., 2001; Roman et al., 2001). Surprisingly, knockdown of *Stat92E* using the neuron-specific driver *elav*GS did not alter JAK/STAT reporter activity relative to controls (**Fig. 2B**). In contrast, glial specific knockdown of *Stat92E* using the *repo*GS driver completely abolished JAK/STAT reporter activity following TBI (**Fig. 2C**). These results indicate that JAK/STAT activation post injury occurred primarily in glia.

**Figure 2.**
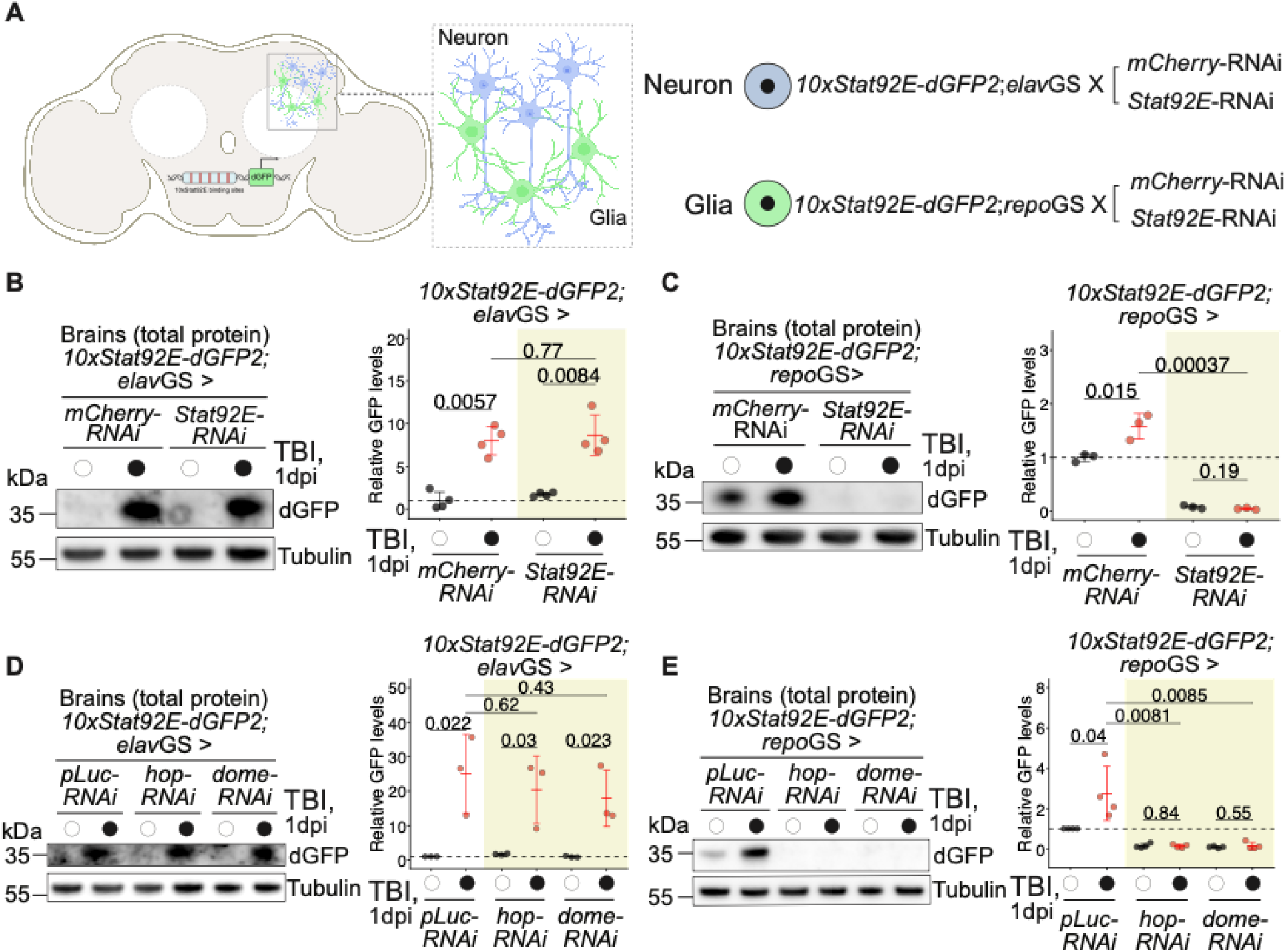
JAK/STAT pathway is acutely activated in glia upon TBI. A. (Left) Simple illustration of cellular composition of the *Drosophila* brains. (Right) *Drosophila* cross scheme to probe the cellular specificity of JAK/STAT pathway activation. Figures created with BioRender. B. Immunoblot (left) and quantification (right) of GFP protein levels from JAK/STAT reporter *10xStat92E-dGFP2* brains with or without neuronal *Stat92E* knockdown. Brains were dissected 1 day post sham or dTBI injury. Each point represents one biological replicate (10 brains); n = 4 biological replicates/condition. Two-way ANOVA with Tukey’s test, interaction *p* = 0.957. C. Immunoblot (left) and quantification (right) of GFP protein levels from JAK/STAT reporter *10xStat92E-dGFP2* brains with or without glial *Stat92E* knockdown. Brains were dissected 1 day post sham or dTBI injury. Each point represents one biological replicate (10 brains); n = 4 biological replicates/condition. Two-way ANOVA with Tukey’s test, interaction *p* = 0.0028. D. Immunoblot (left) and quantification (right) of GFP protein levels from JAK/STAT reporter *10xStat92E-dGFP2* brains with or without neuronal *hop* and *dome* knockdown. Brains were dissected 1 day post sham or dTBI injury. Each point represents one biological replicate (10 brains); n = 3 biological replicates/condition. Two-way ANOVA with Tukey’s test, interaction *p* = 0.669. E. Immunoblot (left) and quantification (right) of GFP protein levels from JAK/STAT reporter *10xStat92E-dGFP2* brains with or without glial *hop* and *dome* knockdown. Brains were dissected 1 day post sham or dTBI injury. Each point represents one biological replicate (10 brains); n = 4 biological replicates per condition. Two-way ANOVA with Tukey’s test, interaction *p* = 0.0077.

The JAK/STAT pathway is canonically activated through its signaling components, which consist of a non-receptor tyrosine kinase JAK (*hop*, *hopscotch*) and a transmembrane receptor for cytokines (*dome*, *domeless*) (Amoyel & Bach, 2012b). In other contexts, such as Wallerian degeneration, however, JAK/STAT is activated through the Draper-mediated engulfment pathway (Doherty et al., 2014; Lu et al., 2017). To determine the mechanism of activation following TBI, we examined JAK/STAT reporter activity after knocking down core pathway components (*hop* and *dome*) in a cell type-specific manner. Glial knockdown of either gene abolished reporter activity in a manner indistinguishable from glial knockdown of *Stat92E*; whereas neuronal knockdown had no detectable effect (**Fig. 2D, E**). These data indicate that TBI-induced JAK/STAT activation occurs primarily in glia and is mediated through canonical signaling components, distinguishing it mechanistically from Wallerian degeneration.

### Glial JAK/STAT pathway acutely promotes protective stress responses post TBI

Having demonstrated that JAK/STAT is acutely activated in glia following dTBI, we investigated its functional role in injury responses. We performed a lifespan analysis of flies with glial *Stat92E* knockdown with or without dTBI. These animals had a shortened lifespan and were more sensitive to dTBI (**Fig. 3A**). This indicates that *Stat92E* in glia is required to sustain normal animal health and is essential for post-TBI recovery. We next asked whether sustained activation of JAK/STAT is similarly beneficial. To address this, we expressed a constitutively activated form of JAK kinase *hop* (*hop[tum-l]*) in glia or neurons in adults using the GeneSwitch system. Unlike neuronal expression of *hop[tum-l]* having minimal effects on lifespan, glial expression markedly shortened lifespan (**Fig. 3B, C**). These findings suggest that transient activation of glial JAK/STAT signaling is protective following injury, whereas chronic activation is deleterious.

**Figure 3.**
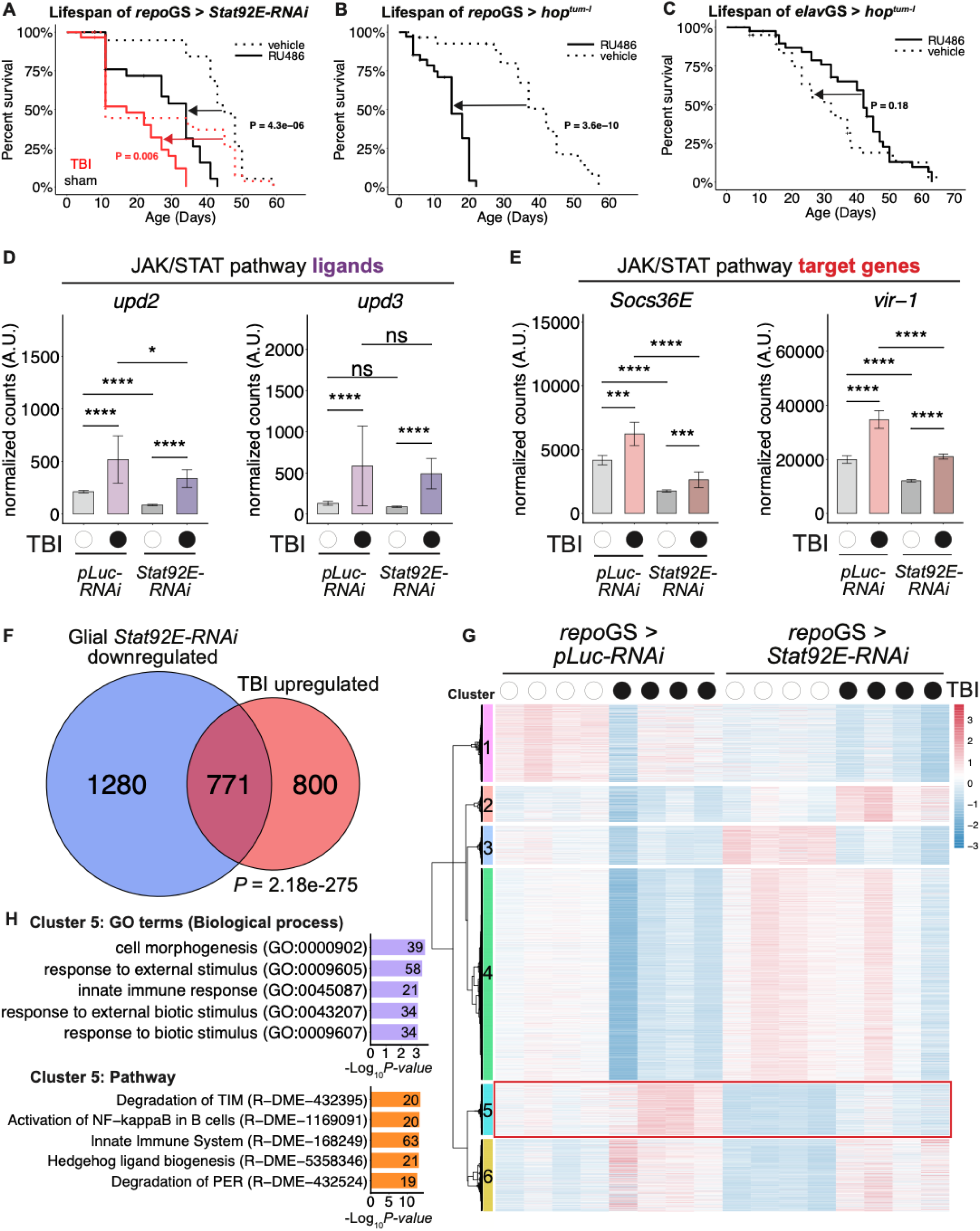
Glial JAK/STAT pathway acutely promotes protective stress responses post TBI. A. Post-injury survival analysis of animals with (RU486, solid line) or without (vehicle, dashed line) *Stat92E* knockdown in glia subjected to sham (black) or dTBI (red) injury. *n* = 100 per condition, five vials of 20 flies. Kaplan-Meier analysis with log-rank test. B. Lifespan analysis of animals with (RU486, solid line) or without (vehicle, dashed line) constitutive activation of JAK/STAT pathway in glia. *n* = 100 per condition, five vials of 20 flies. Kaplan-Meier analysis with log-rank test. C. Lifespan analysis of animals with (RU486, solid line) or without (vehicle, dashed line) constitutive activation of JAK/STAT pathway in neurons. *n* = 100 per condition, five vials of 20 flies. Kaplan-Meier analysis with log-rank test. D. Normalized RNA-seq read counts of JAK/STAT ligands (*upd2*, *upd3*) in *Drosophila* brains with or without glial *Stat92E* knockdown 1 day post sham or dTBI injury. \*\*\*\**p* < 0.0001, \**p* < 0.05, ns not significant. Statistical analysis from RNA-seq differential expression analysis. For *upd2* read counts, from left to right comparisons: *p* = 3.49E-06, *p* = 1.07E-05, *p* = 0.0239, *p* = 2.03E-14. For *upd3* read counts, from left to right comparisons: *p* = 2.68E-05, ns not significant, *p* = 2.14E-07. E. Normalized RNA-seq read counts of JAK/STAT transcriptional targets (*Socs36E*, *vir-1*) in *Drosophila* brains with or without glial *Stat92E* knockdown 1 day post sham or dTBI injury. \*\*\*\**p* < 0.0001, \*\*\**p* < 0.001. Statistical analysis from RNA-seq differential expression analysis. For *Socs36E* read counts, from left to right comparisons: *p* = 0.0004, *p* = 2.23E-13, *p* = 1.28E-17, *p* = 0.0002. For *vir-1* read counts, from left to right comparisons: *p* = 2.74E-25, *p* = 1.26E-18, *p* = 1.25E-22, *p* = 1.09E-27. F. Venn diagram showing the overlap between genes downregulated with glial *Stat92E* knockdown (*repo*GS>*Stat92E-RNAi* versus *pLuc-RNAi*, 1 day post injury) and genes upregulated with dTBI (dTBI versus sham, *repo*GS>*pLuc-RNAi*). Hypergeometric test. G. Heatmap showing hierarchical clustering of z-score normalized gene expression counts of the union of DEGs (*P-adj* < 0.05) across all comparisons among groups (n = 4 biological replicates/condition), including *Drosophila* brains with or without glial *Stat92E* knockdown 1d post sham or dTBI injury. Cluster 5 is highlighted with red. H. GO terms and pathway enrichment of the genes in cluster 5 of Fig. 3G (upregulated by dTBI and downregulated by glial *Stat92E* knockdown (genes in cluster 5 of Fig. 3G).

Given the acute activation of JAK/STAT following TBI and its requirement for glial Stat92E in recovery, we sought to define the early transcriptional programs regulated by glia after injury. We performed transcriptional profiling of *Drosophila* brains subjected to TBI or sham injury after glial *Stat92E* knockdown (**SFig. 4A**). Approximately 50% (771/1571) of genes upregulated by TBI were downregulated upon glial *Stat92E* reduction, including canonical JAK/STAT ligands and transcriptional target genes (**Fig. 3D-F**). These results indicate that activation of the JAK/STAT pathway following TBI is largely dependent on *Stat92E* in glia. To further define downstream pathways activated by glial JAK/STAT that mediate its protective effects after injury, we performed a hierarchical clustering of differentially expressed genes across all conditions followed by Gene Ontology (GO) term and pathway enrichment analysis. Glial *Stat92E*-regulated genes were enriched for “stress response”, “innate immune system” and proteasome terms **(Fig. 3G, H; SFig. 4B)**. Similar pathways have been implicated in protective brain responses to dTBI, and augmentation of these pathways mitigates neurodegeneration and lifespan deficits (Saikumar et al., 2020). Taken together, these findings suggest that glial JAK/STAT signaling promotes protective responses during the acute phases of TBI, potentially through activation of stress-response pathways.

### AP-1 and JAK/STAT pathway exhibit distinct temporal dynamics following TBI

The temporal pattern of glial JAK/STAT activation following TBI partially resembled the dynamics previously observed for glial AP-1 signaling (Byrns et al., 2021). Similar to JAK/STAT, AP-1 is acutely activated in glia post TBI, and promotes protective responses during early injury (Byrns et al., 2021, 2024). However, unlike JAK/STAT signaling, which was transient (**Fig. 1H**), AP-1 activation persists long after injury. We assessed expression level of JAK/STAT pathway components following glial AP-1 inhibition. Under these conditions, transcriptional activation of JAK/STAT pathway core components (*dome*, *upd2*, and *upd3*) and target genes (*Socs36E*, *vir-1*, and *zfh1*) remained upregulated following injury (**SFig. 1B, C and E**). Thus, AP-1 is not required for acute activation of the JAK/STAT pathway.

### HP1a protein levels decline post TBI

Our findings indicated a JAK/STAT transcriptional response is activated after dTBI; however, another impact of JAK/STAT activation could be destabilization of HP1a from heterochromatin (Amoyel & Bach, 2012b). Stat92E colocalizes and can be co-immunoprecipitated with HP1a in nuclei of the *Drosophila* embryo (Shi et al., 2008). Stat92E is thought to physically interact with HP1a to enhance heterochromatin stability; activation of JAK/STAT will lead to the phosphorylation of Stat92E and its release from HP1a (**SFig 5A**). Given these data, we considered that HP1a levels might become affected in the brain after dTBI. Indeed, western immunoblotting of brains after dTBI showed a consistent reduction of HP1a protein post injury (**Fig. 4A, B**); whereas, HP1a transcript levels remained unaffected (**SFig. 5B**). These data indicated that HP1a protein becomes reduced in the fly brain in response to dTBI.

**Figure 4.**
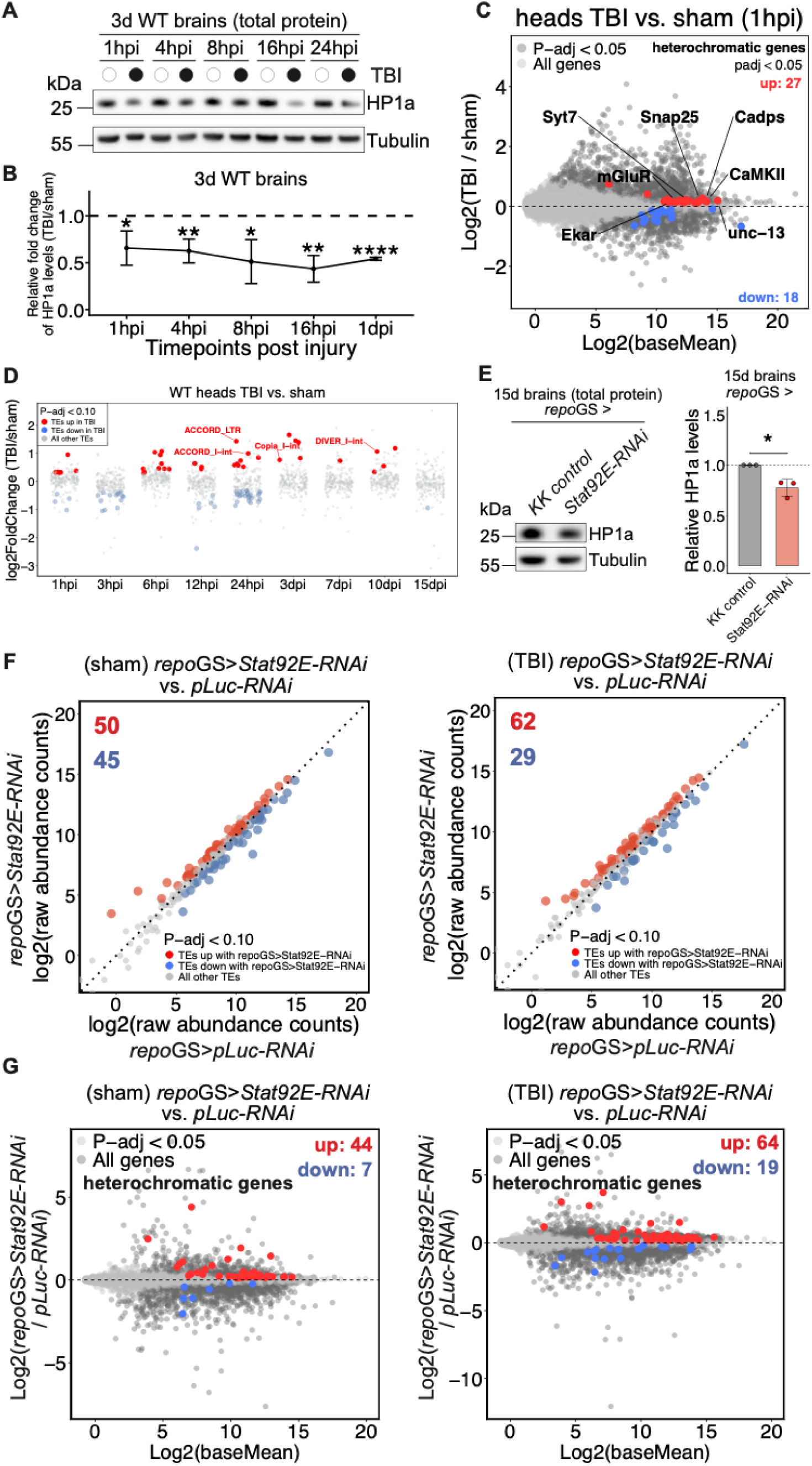
HP1a levels decline following TBI and are regulated by glial Stat92E. A. Immunoblot of HP1a protein from brains with *w^1118^* brains dissected 1hr, 4hr, 8hr, 16hr, 1d post sham or dTBI injury. n = 10 brains/biological replicate; n = 3 biological replicates/condition. B. Quantification of Fig. 4A. Each point represents one biological replicate (10 brains); n = 3 biological replicates/condition. \*\*\*\**p* < 0.0001, \*\**p* < 0.01, \**p* < 0.05. Unpaired two-tailed Student’s t-test. For left to right comparisons *p* = 0.0309, *p* = 0.0069, *p* = 0.0227, *p* = 0.0024, *p* = 9.623E-07. C. MA plot showing differential expression of heterochromatin-embedded genes in *repo*GS>*UAS-puckered* (treated with vehicle) *Drosophila* heads 1hr post dTBI. Significantly upregulated and downregulated heterochromatin-embedded genes are highlighted in red and blue respectively. D. Dot plot showing differentially expressed transposable elements (TEs) in *Drosophila* heads at 1hr, 3hr, 6hr, 12hr, 24hr, 3d, 7d, 10d, 15d following sham or dTBI injury. E. Immunoblot (left) and quantification (right) of HP1a protein from brains with or without glial *Stat92E* knockdown. Each point represents one biological replicate (10 brains); n = 3 biological replicates/condition. \**p* < 0.05. Unpaired two-tailed Student’s t-test, *p* = 0.0103. F. Scatterplot of differentially expression of transposable elements in *Drosophila* brains with or without glial *Stat92E* knockdown. Plots show *repo*GS>*Stat92E-RNAi* versus *repo*GS>*pLuc-RNAi* samples 1hr post sham (left) or dTBI (right). Significantly upregulated and downregulated TEs are highlighted in red and blue respectively. G. MA plots showing differential expression of heterochromatin-embedded genes in *Drosophila* brains with or without glial *Stat92E* knockdown. Plots show *repo*GS>*Stat92E-RNAi* versus *repo*GS>*pLuc-RNAi* samples 1hr post sham (left) or dTBI (right). Significantly upregulated and downregulated heterochromatin-embedded genes are highlighted in red and blue respectively.

Given that HP1a associates with heterochromatin to silence TEs and heterochromatin-embedded genes (Eissenberg & Elgin, 2014; Schoelz & Riddle, 2022), we next asked whether dTBI alters the expression of normally repressed genomic elements. Transcript levels of heterochromatin-embedded genes and TEs were dysregulated: heterochromatin-embedded genes became mostly upregulated (**Fig. 4C**) and roughly equal numbers of TEs were upregulated and downregulated after dTBI (**Fig. 4D**), suggesting an impact on heterochromatin. HP1a protein levels were also reduced upon glial *Stat92E* knockdown (**Fig. 4E**), and there was a trend toward upregulation of TEs (**Fig. 4F**) and heterochromatin-embedded genes (**Fig. 4G**). To assess the full repertoire of genes that may become dysregulated by loss of HP1a levels, we targeted glial *HP1a* using RNAi and performed transcriptomic profiling of brains with or without dTBI (**SFig. 6A**). 16.5% (63/381) of genes that were upregulated by glial *HP1a* knockdown were also upregulated by dTBI (**SFig. 6B**). The significant overlap with brain transcriptome after dTBI is consistent with a loss of HP1a in glia with dTBI. Taken together, these results suggest that glial JAK/STAT activation promotes beneficial acute stress responses following injury, but may also have deleterious impact associated with reduced glial HP1a.

### Glial HP1a loss impacts lifespan

Global upregulation of HP1a in whole animals extends lifespan, whereas reduction shortens lifespan, indicating HP1a dosage is critical to the animal (Larson et al., 2012a). To examine the specific consequences of *HP1a* downregulation in brain health, we performed *HP1a* knockdown in neurons versus glia in adult animals. These data showed that there was an increase in sensitivity to dTBI and a reduction of lifespan in flies with glial *HP1a* knockdown; surprisingly, there was little effect on flies with neuronal *HP1a* knockdown (**Fig. 5A-D**). We confirmed reduction of HP1a by western immunoblotting. Thus, HP1a appears functionally critical in glia to maintain a healthy lifespan and proper response to dTBI. Loss of HP1a is expected to activate TEs and heterochromatin-embedded genes (Eissenberg & Elgin, 2014) and we did observe an upregulation of TEs (*Accord, Copia2*) and heterochromatin-embedded genes (*UNC-13*) upon glial *HP1a* knockdown, but not upon neuronal *HP1a* knockdown (**Fig. 5E-F**). Transcriptomic profiling of glial *HP1a* knockdown showed an enrichment of lipid metabolism terms among upregulated genes and cell cycle terms among downregulated genes, indicating a shift in lipid metabolic programs and a defect in cell proliferation similar to the age-associated senescence pattern (Byrns et al., 2024) (**Fig. 5H; SFig. 6C**). Since HP1a loss appears to be an outcome of JAK/STAT activation, we asked to what extent the transcriptional landscape of glial *HP1a* knockdown overlapped the one with glial *Stat92E* knockdown. 27.03% (103/381) of genes that were upregulated by glial *HP1a* knockdown were also upregulated by glial *Stat92E* knockdown (**Fig. 5I; SFig. 6D)**. Hierarchical clustering of the union of upregulated genes showed both shared and distinct transcriptional signatures (**SFig. 6E**). In particular, a subset of genes involved in metabolic pathways was upregulated in both conditions (**SFig. 6F**), indicating HP1a loss may contribute to part of the transcriptional response to JAK/STAT activation upon dTBI. Taken together, these data suggest that loss of glial HP1a negatively impacts animal lifespan and upregulates TEs and heterochromatin-embedded genes.

**Figure 5.**
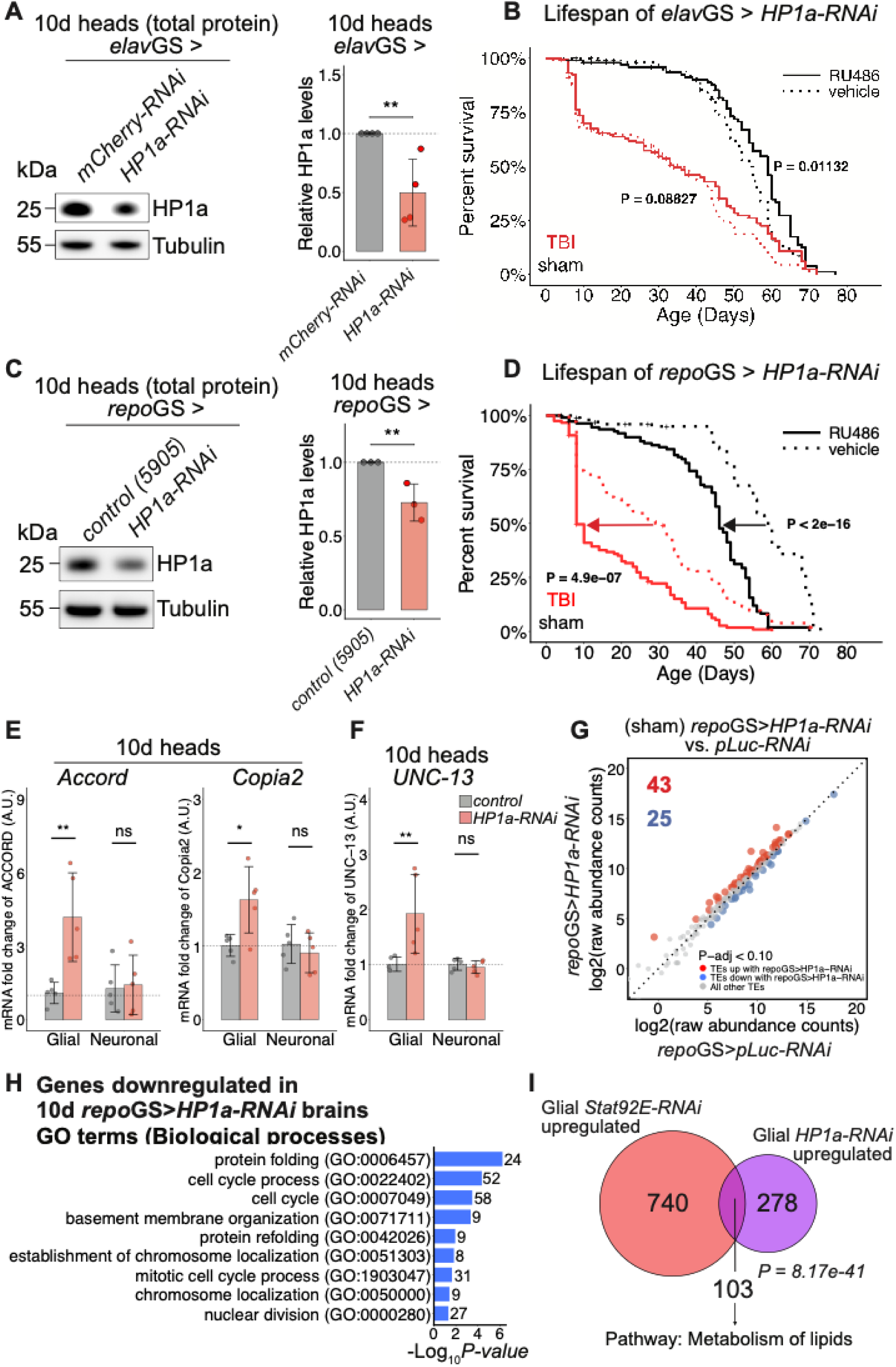
Detrimental effects of glial HP1a loss are due to TE activation and heterochromatin-embedded gene upregulation. A. Immunoblot (left) and quantification (right) of HP1a protein from brains with or without neuronal *HP1a* knockdown. Each point represents one biological replicate (10 brains); n = 4 biological replicates/condition. \*\**p* < 0.01. Unpaired one-tailed Student’s t-test, *p* = 0.0061. B. Post-injury survival analysis of animals with (RU486, solid line) or without (vehicle, dashed line) *HP1a* knockdown in neuron subjected with sham (black) or dTBI (red) injury. *n* = 100 per condition, five vials of 20 flies. Kaplan-Meier analysis with log-rank test. C. Immunoblot (left) and quantification (right) of HP1a protein from brains with or without glial *HP1a* knockdown. Each point represents one biological replicate (10 brains); n = 3 biological replicates/condition. \*\**p* < 0.01. Unpaired one-tailed Student’s t-test, *p* = 0.0099. D. Post-injury survival analysis of animals with (RU486, solid line) or without (vehicle, dashed line) *HP1a* knockdown in glia subjected with sham (black) or dTBI (red) injury. *n* = 100 per condition, five vials of 20 flies. Kaplan-Meier analysis with log-rank test. E. Relative mRNA expression of transposable element *Accord and Copia2* by RT-qPCR in *Drosophila* heads with glial or neuronal *HP1a* knockdown. Each point represents one biological replicate (15 heads); n = 5 biological replicates/condition. \*\**p* < 0.01, * *p* < 0.05, ns, not significant. Two-way ANOVA with Tukey’s test. For *Accord* expression, from left to right comparisons: *p* = 0.0047, *p* = 0.9972, interaction *p* = 0.0151. For *Copia2* expression, from left to right comparisons: *p* = 0.0237, *p* = 0.9261, interaction *p* = 0.0149. F. Relative mRNA expression of heterochromatin-embedded gene *Unc13* by RT-qPCR in *Drosophila* heads with glial or neuronal *HP1a* knockdown. Each point represents one biological replicate (15 heads); n = 5 biological replicates/condition. \*\**p* < 0.01, * *p* < 0.05, ns, not significant. Two-way ANOVA with Tukey’s test. From left to right comparisons: *p* = 0.0062, *p* = 0.9962, interaction *p* = 0.0101. G. Scatterplot of differentially expressed transposable elements in *Drosophila* brains with or without glial *HP1a* knockdown. Significantly upregulated and downregulated TEs are highlighted in red and blue respectively. H. GO terms of the genes downregulated by glial *HP1a* knockdown in *Drosophila* brains. I. Venn diagram showing the overlap between genes upregulated with glial *HP1a* knockdown (*repo*GS>*HP1a-RNAi* versus *pLuc-RNAi*) and genes upregulated with glial *Stat92E* knockdown (*repo*GS>*Stat92E-RNAi* versus *pLuc-RNAi*). Hypergeometric test.

### Consequences of TE activation in glia

As HP1a is a key regulator of heterochromatin stability and suppresses transposable elements (Eissenberg & Elgin, 2014), we next asked whether TE activation in glia could directly contribute to detrimental effects on lifespan and brain health. TEs activate with aging in different tissues of the fly, including the brain (Jiang et al., 2013; W. Li et al., 2013; Yang et al., 2022). Upregulating chromatin factors to maintain heterochromatin condensation or treating with a reverse transcriptase inhibitor to restrict retrotransposon activity has been proposed to constrain TEs. Artificial upregulation of a single element *gypsy* (or *mdg4*) in whole flies is associated with lifespan reduction (Rigal et al., 2022). To assess detrimental effects of TE activation in the brain, we upregulated a *gypsy* element in a neuronal or glial specific manner. Lifespan analysis showed flies with upregulation of *gypsy* in glia had a reduced lifespan (**Fig. 6A**), whereas expression in neurons had minimal effect (**Fig. 6B**). Thus, *gypsy* upregulation in glia is deleterious.

**Figure 6.**
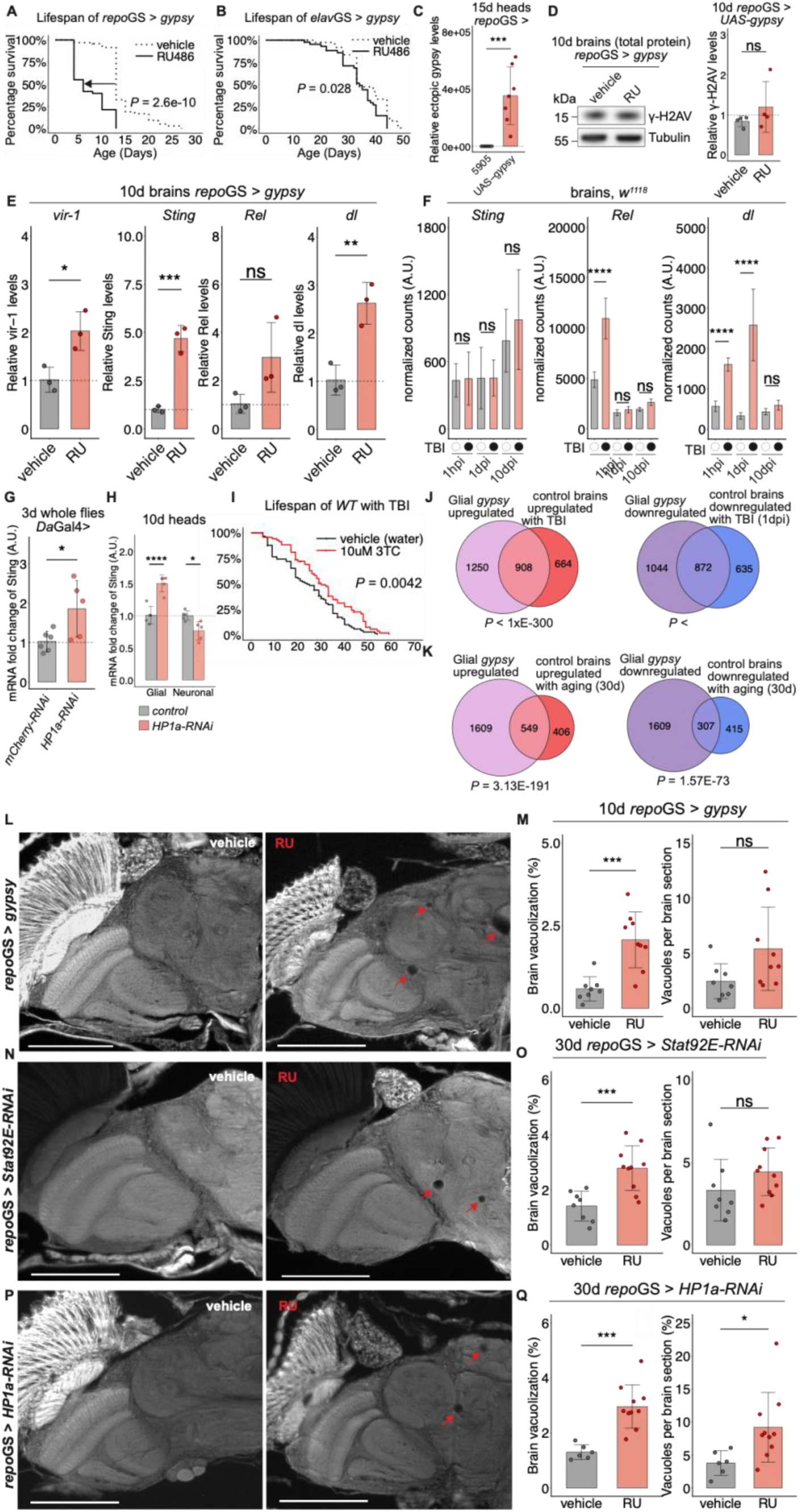
Consequence of TE upregulation in glia to the brain. A. Lifespan analysis of animals with (RU486, solid line) or without (vehicle, dashed line) *gypsy* upregulation in glia. *n* = 100 per condition, five vials of 20 flies. Kaplan-Meier analysis with log-rank test. B. Lifespan analysis of animals with (RU486, solid line) or without (vehicle, dashed line) *gypsy* upregulation in neuron. *n* = 100 per condition, five vials of 20 flies. Kaplan-Meier analysis with log-rank test. C. Relative mRNA expression of ectopic *gypsy* by RT-qPCR in *Drosophila* heads with glial *gypsy* upregulation. Each point represents one biological replicate (15 heads); n = 7 biological replicates/condition. \*\*\**p* < 0.001. Unpaired two-tailed Student’s t-test, *p* = 0.00056. D. Immunoblot (left) and quantification (right) of γ-H2AV protein from brains with or without glial *gypsy* upregulation. Each point represents one biological replicate (10 brains); n = 4 biological replicates/condition. Unpaired two-tailed Student’s t-test, ns, not significant. E. Relative mRNA expression of inflammatory genes (*vir-1*, *Sting*, *Rel*, *dl*) in Drosophila brains with glial *gypsy* upregulation. Each point represents one biological replicate (10 brains); n = 3 biological replicates/condition. \*\*\**p* < 0.001, \*\**p* < 0.01, \**p* < 0.05. Unpaired two-tailed Student’s t-test. For *vir-1* levels, *p* = 0.022. For *Sting* levels, *p* = 0.0008. For *Rel* levels, ns, not significant. For *dl* levels, *p* = 0.0066. F. Normalized RNA-seq read counts of inflammatory genes (*vir-1*, *Sting*, *Rel*, *dl*) in *Drosophila* brains with or without TBI. \*\*\*\**p* < 0.0001, ns, not significant. Statistical analysis from RNA-seq differential expression analysis. For *Sting* read counts, ns, not significant. For *Rel* read counts, from left to right comparisons: *p* = 8.97E-12, ns not significant. For *dl* read counts, from left to right comparisons: *p* = 8.97E-12, *p* = 1.17E-45, ns, not significant. G. Relative mRNA expression of *Sting* by RT-qPCR in whole flies with ubiquitous knockdown of *HP1a*. Each point represents one biological replicate (2-3 flies); n = 6 biological replicates/condition. \**p* < 0.05. Unpaired two-tailed Student’s t-test, *p* = 0.027. H. Relative mRNA expression of Sting by RT-qPCR in heads with glial or neuronal *HP1a* knockdown. Each point represents one biological replicate (15 heads); n = 5 biological replicates/condition. \*\**p* < 0.01, * *p* < 0.05, ns. Two-way ANOVA with Tukey’s test. From left to right comparisons: *p* = 5.91E-4, *p* = 0.0372, interaction *p* = 6.44E-06. I. Post-injury survival analysis of animals with (red line) or without (black line) 3TC treatment. *n* = 100 per condition, five vials of 20 flies. Kaplan-Meier analysis with log-rank test. J. From left to right: Venn diagram showing the overlap between genes upregulated with glial *gypsy* upregulation (RU versus vehicle treatment, *repo*GS>*gypsy*) and genes upregulated with TBI (dTBI versus sham, *repo*GS>*pLuc-RNAi*); Venn diagram showing the overlap between genes downregulated with glial *gypsy* upregulation (RU versus vehicle treatment, *repo*GS>*gypsy*) and genes downregulated with TBI (dTBI versus sham, *repo*GS>*pLuc-RNAi*). K. From left to right: Venn diagram showing the overlap between genes upregulated with glial *gypsy* upregulation (RU versus vehicle treatment, *repo*GS>*gypsy*) and genes upregulated with aging (aged versus young, *repo*GS>*pLuc-RNAi*); Venn diagram showing the overlap between genes downregulated with glial *gypsy* upregulation (RU versus vehicle treatment, *repo*GS>*gypsy*) and genes downregulated with aging (aged versus young, *repo*GS>*pLuc-RNAi*). Hypergeometric test. L. Representative paraffin sections for brain vacuolization from brains with glial *gypsy* upregulation at 10d. Brain vacuoles highlighted by red arrows. M. Quantification of Fig. 6L. Number of vacuoles per brain and total vacuole areas per brain with glial *gypsy* upregulation at 10d. Each point represents one brain; n = 6-10 brains/condition. \*\*\****p*** < 0.001. Unpaired two-tailed Student’s t-test. *p* = 0.00036, ns, not significant. N. Representative paraffin sections for brain vacuolization from brains with glial *Stat92E knockdown* at 30d. Brain vacuoles highlighted by red arrows. O. Quantification of Fig. 6N. Number of vacuoles per brain and total vacuole areas per brain with glial *Stat92E* knockdown at 30d. Each point represents one brain; n = 6-10 brains/condition. \*\*\**p* < 0.001. Unpaired two-tailed Student’s t-test. *p* = 0.00084, ns, not significant. P. Representative paraffin sections for brain vacuolization from brains with glial *HP1a* knockdown at 30d. Brain vacuoles highlighted by red arrows. Q. Quantification of Fig. 6P. Number of vacuoles per brain and total vacuole areas per brain with glial *HP1a* knockdown at 30d. Each point represents one brain; n = 6-10 brains/condition. \*\*\**p* < 0.001, \**p* < 0.05. Unpaired two-tailed Student’s t-test. For number of vacuoles, *p* = 0.031. For total vacuole areas, *p* = 0.00022.

The potential negative impacts of TE activation include 1) inducing genome instability via DNA double-strand breaks (Gasior et al., 2006; Gorbunova et al., 2021), 2) activating immune responses as TE transcripts are recognized as invading pathogens (Gorbunova et al., 2021; Hartmann, 2017), 3) disrupting normal gene expression through retrotransposition or insertions (Gorbunova et al., 2021; Hancks & Kazazian, 2016), and 4) competing with housekeeping genes for essential transcription factors and cellular resources (Asimi et al., 2022). To investigate underlying mechanisms, we first examined whether *gypsy* activation induced more DNA double-strand breaks. However, *gypsy* expression in glia did not significantly impact γ-H2AV levels, a marker of dsDNA break, in fly brains (**Fig. 6C, D**). To determine whether glial *gypsy* upregulation triggered an immune response, we assessed levels of inflammatory genes. RT-qPCR showed that genes including *Sting*, *vir-1*, and *dl* were significantly higher in animal brains with glial *gypsy* upregulation compared to controls (**Fig. 6E**). *Rel*, *vir-1* and *dl* transcripts were also higher in senescent glia compared to non-senescent glia and neurons after dTBI (**SFig. 7A**). Similarly, *Rel* and *dl* transcripts were higher in the brain post TBI by whole brain RNA-seq (**Fig. 6F**). These data indicated that immune pathways are activated upon both *gypsy* upregulation and dTBI. To assess the impact of HP1a loss on immune responses, we examined mRNA levels of *Sting* with knockdown of *HP1a* in different tissues. While neuronal *HP1a* knockdown showed no effects on *Sting* mRNA levels, RT-qPCR data revealed that *Sting* was upregulated upon *HP1a* knockdown in whole body and in heads with knockdown in glia (**Fig. 6G-H**). To determine whether restricting TE activity could rescue the deleterious consequences of dTBI, we treated flies with 3TC (Lamivudine, a reverse transcriptase inhibitor) after dTBI. Lifespan analysis showed that 3TC treatment had an effect to rescue animal lifespan (24.27% extension) (**Fig. 6I**). This finding suggests that restriction of TE activity after dTBI, which is associated with loss of HP1a in glia and activation of immune genes, can be protective after injury.

To evaluate the full outcome of *gypsy* TE expression on the brain and how TE activation contributes to the consequence of TBI and brain aging, we also performed transcriptomic profiling of brains with or without *gypsy* expression in glia (**SFig. 7B**). 42.08% (908/2158) of genes that were upregulated by glial *gypsy* expression, were upregulated by dTBI, while 45.51% (872/1916) of genes that were downregulated by glial *gypsy* expression, were downregulated by dTBI (**Fig. 6J**). Similarly, 25.44% (549/2158) of genes that were upregulated by glial *gypsy* upregulation were also upregulated with aging, while 16.02% (307/1916) of genes that were downregulated by glial *gypsy* expression, were also downregulated with aging (**Fig. 6K**). The similarity between the transcriptome of the brains with glial *gypsy* upregulation and the transcriptome of brains with TBI or aging, is consistent with a contribution from TEs to the outcome of TBI and brain aging. Moreover, brain vacuolization levels — a hallmark of brain degeneration — increases with dTBI and aging (Byrns et al., 2021; Saikumar et al., 2020). To determine if TE upregulation can lead to similar brain degeneration, we assessed brain vacuolization levels in the context of glial *gypsy* upregulation. Indeed, there is an about 2.5-fold increase in brain vacuolization levels upon glial *gypsy* upregulation compared to controls (**Fig. 6L, M**). Likewise, brain vacuolization levels in other situations when TEs are broadly upregulated, including when *Stat92E* or *HP1a* was knocked down, were also significantly increased (**Fig. 6N-Q**). Together, these data indicate that transposable element activation in glia contributes to brain degeneration.

### JAK/STAT activation, HP1a loss, and TE activation with age

Given our data that glial JAK/STAT activation, HP1a loss and TE dysregulation occur with dTBI, and TE dysregulation has been noted with age (W. Li et al., 2012; Wood et al., 2010; Yang et al., 2022), we considered the extent to which the processes that occur with glial JAK/STAT activation may also occur with normal brain aging. Transcriptomic profiling of fly brains with age (Srinivasan et al., 2022) indicated that JAK/STAT components (*Stat92E* and *upd3*) and target genes (*vir-1* and *zfh1*) became upregulated with age (**Fig. 7A**). 63.94% (610/954) of genes upregulated with aging were also downregulated with glial *Stat92E* knockdown, including JAK/STAT target genes, suggesting that chronic activation of JAK/STAT with age is dependent on *Stat92E* in glia (**Fig. 7B**). By western immunoblot, we also observed that HP1a protein levels were downregulated in the brain with age (**Fig. 7D**). 16.04% (153/954) of genes upregulated with age were upregulated upon glial *HP1a* knockdown, consistent with HP1a loss in glia (**Fig. 7C**). Extensive previous work has shown that TEs become de-repressed with age (W. Li et al., 2013; Wood et al., 2016; Yang et al., 2022), which is also notable in our brain datasets of 20d and 50d old compared to 3d old animals (**Fig. 7E; SFig. 7C, D**). Most of the upregulated TEs are classified as long terminal repeats, and among them, the *gypsy* class were the most abundant (**Fig. 7F**). To further examine the cell-type specificity of TE upregulation with age, we assessed TE levels in FACS-sorted cell populations of the aged fly brains (Perlegos et al., 2024) — more TEs were upregulated with age in glial cells than in neuronal cells (**SFig. 7E**). Using additional datasets, we found that, among glial subtypes, astrocytes and ensheathing glia showed upregulated TEs (**SFig. 7F**) (Sheng et al., 2023). Overall, these data support the hypothesis that there is functional heterochromatin loss associated with HP1a reduction in glia after dTBI and with age.

**Figure 7.**
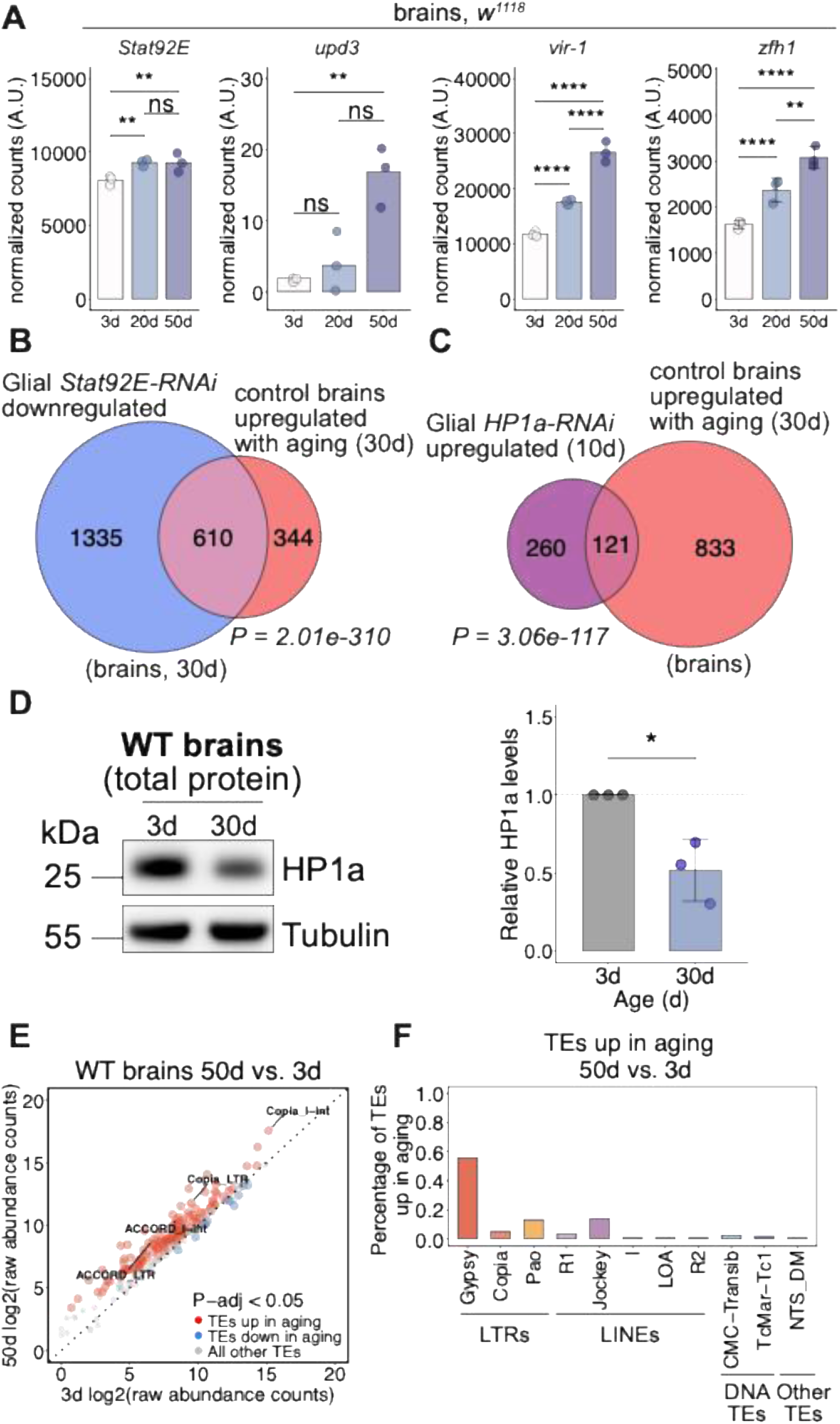
Age induces JAK/STAT activation, HP1a protein decreases and TE activation in the fly brains. A. Normalized RNA-seq read counts of JAK/STAT genes (*Stat92E*, *upd3*, *vir-1*, *zfh1*) in *Drosophila* brains with aging. \*\*\*\**p* < 0.0001, \*\**p* < 0.01, ns, not significant. Statistical analysis from RNA-seq differential expression analysis. For *Stat92E* read counts, from left to right comparisons: *p* = 0.0089, *p* = 0.0082, ns, not significant. For *upd3* read counts, from left to right comparisons: *p* = 0.0065, not significant. For *vir-1* read counts, from left to right comparison: *p* = 2.80E-17, *p* = 4.37E-30, *p* = 4.57E-17. For *zfh1* read counts, from left to right comparisons: *p* = 1.99E-07, *p* = 4.43E-20, *p* = 0.0019. B. Venn diagram showing the overlap between genes downregulated with glial *Stat92E knockdown* (*repo*GS>*Stat92E-RNAi vs. pLuc-RNAi*, 30d) and genes upregulated with aging (aged versus young, *repo*GS>*pLuc-RNAi*). Hypergeometric test. C. Venn diagram showing the overlap between genes upregulated with glial *HP1a knockdown* (*repo*GS>*HP1a-RNAi vs. pLuc-RNAi*, 10d) and genes upregulated with aging (aged versus young, *repo*GS>*pLuc-RNAi*). Hypergeometric test. D. Immunoblot(left) and quantification (right) of HP1a protein from young (3d) or aged (30d) brains. Each point represents one biological replicate (10 brains); n = 3 biological replicates/condition. \**p* < 0.05. Unpaired two-tailed Student’s t-test. *p* = 0.014. E. Scatterplot of differentially expressed transposable elements in wild-type (*w^1118^*) *Drosophila* brains with aging comparing 50 days old samples versus 3 days samples. Significantly upregulated and downregulated TEs are highlighted in red and blue respectively. F. Classification of transposable elements upregulated in wild-type (*w^1118^*) *Drosophila* brains comparing 50 days old samples versus 3 days old samples.

## Discussion

Our data show that, in *Drosophila*, head-specific TBI induces activation of the JAK/STAT pathway in glia, where it induces transcriptional programs associated with protective cellular responses, while also leading to reduced HP1a protein levels (**SFig. 9)**. Reduction of HP1a is a consequence of activation of the JAK/STAT pathway, due to loss of a Stat92E/HP1a interaction (W. X. Li, 2008; Shi et al., 2008). HP1a is essential for maintenance of heterochromatin (Eissenberg & Elgin, 2014); its reduction may destabilize normally silenced genomic regions, including transposable elements (TEs) and heterochromatin-embedded genes. TE activation is a well-documented feature of aging (W. Li et al., 2013; Wood et al., 2016; Yang et al., 2022). We show that directed expression of the *gypsy* transposable element in glia is deleterious, leading to reduced lifespan and compromised brain integrity. Together, these data provide new insight into the impact of TBI to activate this pathway and destabilize the chromatin state of glia.

These data and previous findings on the AP-1 pathway (Byrns et al., 2021) indicate at least two signaling pathways become activated in glia with dTBI and with age. The AP-1 pathway becomes activated in a subset of glia in signals driven by the neurons, including mitochondrial compromise (Byrns et al., 2024). AP-1 activation drives this glia subset into senescence, whereby they become enlarged and express a range of genes including for secreted growth factors and proteases. AP-1 is only upregulated in a subset of glia, while glia without AP-1 activation accumulate lipid droplets (Byrns et al., 2024). Given JAK/STAT is activated in both dTBI and aging, a question is how JAK/STAT pathway intersects with AP-1. Our data indicate the dynamics of the two pathways are distinct: the striking elevation in JAK/STAT is later than AP-1 activation, although both pathways seem engaged long-term with age. Similar to the role of JAK/STAT in TBI, AP1 becomes activated acutely for protection, but then fails to return to normal levels; in normal aging brain, glial AP1 gradually activates with age in response to neural decline (Byrns et al., 2024). We found no clear linear connection of these pathways, although analysis of AP-1 positive glia with age indicates they have the highest transcriptional levels of JAK/STAT core and pathway components compared to AP-1 negative glia and neurons (**SFig. 8**). The fly has emerged as an exceptional system in which to study animal and head trauma, with a range of critical pathways and players uncovered, including antioxidant and proteasome response (Barekat et al., 2016; Katzenberger et al., 2013, 2015, 2016; Ratner et al., 2024; Saikumar et al., 2020; Saikumar & Bonini, 2021; Swanson, Rimkus, et al., 2020; Swanson, Trujillo, et al., 2020). Our data showed that JAK/STAT activation occurred largely through *upd3*, although selective knockdown of *upd3* either in glia or neurons was not sufficient to impact pathway activation (**SFig. 3**). Thus, the source of *upd3*, whether from both cell types or other cell types, for example, hemocytes and macrophages or other regions of the animal, such as the gut (Cai et al., 2021) and fat body (Rajan & Perrimon, 2012), remains unaddressed. Our work on head trauma coupled with analysis of brain changes with age, adds the JAK/STAT pathway to the repertoire of pathways critical for brain integrity.

A surprising finding is that glia were substantially more sensitive to dTBI by JAK/STAT activation, as well as to HP1a reduction and *gypsy* upregulation, than neurons in our experimental conditions. We expected neurons and glia to be both susceptible, yet there were limited impacts on lifespan upon manipulation of the same genes in neurons versus glia. Analysis of RNA-seq data on FACS-sorted cell populations shows that transcript levels of JAK/STAT ligands (*upd1*, *upd2*, *upd3*) and pathway components (*dome*, *hop*, *Stat92E*) are broadly comparable between neurons and glia. It is possible that the differential responses *in vivo* of JAK/STAT pathway are not due to the absence of pathway components in neurons, but reflects distinct function in the same pathway across cell-types. Neuronal *Stat92E* has been also implicated in features in the brain including memory formation and ethanol-induced behavior changes (Petruccelli et al., 2020; Wilson et al., 2023). Nevertheless, upon whole head trauma (Byrns et al., 2021), and with age (Byrns et al., 2024), it is the glia that mount robust responses and play critical roles in determining outcome. Importantly, our data suggest that JAK/STAT components normally increase with age, and that HP1a level in the brain becomes reduced with age. This reduction is consistent with other data showing loss of silencing marks and relaxation of the chromatin in cells of the brain with age (Wood et al., 2010). Taken together, the data indicate a loss of chromatin integrity in cells of the brain, especially in glia, with trauma and age.

As noted, we found that glia are far more sensitive to HP1a loss than neurons. HP1a is critical for heterochromatin and silencing of TEs, and animals with knockdown of HP1a in whole animals have a reduced lifespan (Larson et al., 2012b). However, why HP1a shows such a striking cell-type specific role in the brain remains to be determined. Our data suggest that knockdown was effective in neurons, yet at least to that level of knockdown, we detected no consequences on TE activation or lifespan. It may be that the chromatin environment of neurons versus glia is sufficiently different in surveillance mechanisms to maintain a stable environment and prevent deleterious impacts in the face of disruption to chromatin structure (B. Hu et al., 2021). For example, previous studies have shown there are more overlaps between heterochromatin and lamina-associated domains (LADs) in neurons than in glia in *Drosophila* (Pindyurin et al., 2018). Perhaps, there are additional mechanisms that compensate to ensure chromatin stability upon HP1a knockdown in neurons. The role of HP1a in glia highlighted here suggests the possibility that epigenetic regulators function in a cell-type specific manner in brain injury, degeneration and aging. We also found that upregulation of the *gypsy* retrotransposon in glia was detrimental to lifespan but had surprisingly little effect when upregulated in neurons. Inflammatory genes become upregulated in the brain with glial *gypsy* expression, as they are with age (Byrns et al., 2024). Glia are considered resident immune cells and can trigger immune responses to fight against the invading pathogens (Ousman & Kubes, 2012). Transposable elements when expressed may be mistakenly perceived as a viral infection by the glia and thus lead to an elevated inflammatory response. We note that, normally, the brain shows some deterioration with age (Botella José A. et al., 2003; Cao et al., 2013; Fergestad et al., 2006; Greeve et al., 2004; Liu et al., 2012; Song et al., 2022). Our data suggest that dysregulation of TEs with age, which has been widely documented, can lead to brain degeneration.

Overall, our work uncovers a glial mechanism upon dTBI driven by JAK/STAT pathway upregulation that drives transcription of genes beneficial to recovery in the short term, but also leading to HP1a loss and disruption of heterochromatin. There is emerging recognition and understanding that glia play a critical role in brain aging and in disease, for both orchestrating beneficial responses and also driving deleterious effects (Greenhalgh et al., 2020; “Glia Move to the Foreground,” 2024). We also note a striking difference between neurons and glia in terms of signaling responses, chromatin environment and function. Further investigation into the mechanisms for these differences will be helpful for developing strategies to improve brain health in trauma and with age.

## Acknowledgement

We thank S. Zhou and R. Wilson for technical assistance, and members of the Bonini laboratory for feedback on the manuscript. Stocks obtained from the Bloomington Drosophila Stock Center (NIH P40OD018537) were used in this study. This work was supported by R35-NS097275 (to N.M.B).

## Author contribution

Z.J. conceived, designed, and performed experiments, performed statistical analysis, and analyzed data. O.S. performed experiments. C.N.B and A.E.P performed FACS and RNA-seq on FACS-sorted cell populations. N.M.B conceived and designed experiments and supervised the research. Z.J. and N.M.B wrote the manuscript.

## Methods

### Fly resources and work

The fly stocks were purchased from the Bloomington Drosophila Stock Center (BDSC) or Vienna Drosophila Resource Center (VDRC). A complete list of fly stocks is in Supplementary Table 1 and 2. Flies were maintained on cornmeal molasses agar medium (Fly Food R, LabExpress) at 25°C on a 12-hour light/dark cycle. For experiments using the GeneSwitch (GS) system, RU food was prepared by pipetting 100μL of 4mg/ml RU486 (Mifepristone, M8046-1G, Sigma-Aldrich) in 100% ethanol onto fly food; vehicle food was prepared by pipetting 100μL of 100% ethanol onto fly food. Food was allowed to dry for 24h on an orbit shaker. For TBI experiments using flies with GeneSwitch system, adult males were fed on RU or vehicle food for 5d or 10d after eclosion to ensure successful expression. For lifespan experiments, flies were placed on RU or vehicle food after eclosion, and the number of dead or censored flies were recorded after flipping to fresh food every other day.

### dTBI model

TBI experiments were performed using the *Drosophila* TBI (dTBI) as previously described (Saikumar et al., 2020, 2021). Adult male flies were collected at eclosion and aged for 3d before injury. Flies were briefly anesthetized, positioned in custom restraining collars (5 flies per collar), and allowed to recover for 5 min. For TBI, individual flies received a close-head impact generated by a piezoelectric actuator that produced either 35% (mild) or 45% (severe) controlled head compression. For sham injury, flies of same genotype were handled using the same procedures but did not receive head compression. For each experiment, flies of same genotype were randomly assigned to sham or TBI groups. All animals were collared concurrently and were treated with TBI or sham injury at the same time for each replicate. After injury, flies were maintained on standard cornmeal molasses medium and transferred to fresh food every other day.

### RNA sequencing

Total RNA was extracted from dissected brain using Trizol/chloroform followed by purification with the RNA Clean & Concentrator-5 kit (Zymo, R1014). RNA-seq libraries were generated using the TruSeq stranded mRNA Library Preparation kit and sequenced by Admera Health on either Illumina NovaSeq 6000 or Illumina NovaSeq X plus instrument, yielding approximately 40 million paired-end reads per sample (2 x 150 bp). For each genotype, condition, and time point, four biological replicates were prepared.

### RNA-seq analysis

Trim Galore (version 0.6.7) (https://github.com/FelixKrueger/TrimGalore) was used with Cutadapt (version 3.7) (DOI:10.14806/ej.17.1.200) to process the raw paired-end FastQ files and trim the Illumina adaptors. Trimmed pair-end reads were aligned to the *Drosophila melanogaster* reference genome (r6.48) using HISAT2 (version 2.2.1) (Kim et al., 2019) with a list of known splice sites. HISAT2 index was built from *D. melanogaster* reference genome (r6.48). Reads that failed to align were not included in downstream data processing. Samtools (version 1.15.1) (Danecek et al., 2021) was used to convert SAM files to BAM files, sort alignments by coordinates, and index coordinate-sorted BAM files. Aligned sequencing reads were mapped to exonic regions using HTSeq (version 2.0.9) (Putri et al., 2022) with union setting to generate a count table for differential expression analysis using DESeq2 (version 1.34.0) (Love et al., 2014) in R. Genes with low read counts (sum of reads in all samples less than 10) were filtered and not included in downstream analysis. Variation was estimated and removed by RUVs approach in RUVSeq package (version 1.28.0) (Risso et al., 2014) based on replicate samples.

#### Principal component analysis (PCA)

Principal component analysis (PCA) was performed and PCA plots were generated with plotPCA() function from DESeq2 after stabilizing variance. The contribution of each gene to principal component was computed from PCA using prcomp() function from stats package (version 4.1.1) and sorted in descending order to find top loading genes.

#### Differential expression analysis

Independent hypothesis testing was performed using IHW package (version 1.22.0) (Ignatiadis et al., 2016; Ignatiadis & Huber, 2021) with an α cutoff of 0.05. Log fold change shrinkage was performed using lfcshrink() function (Stephens, 2016) from DESeq2 for visualization.

#### Volcano plot

Volcano plots were generated based on adjusted *p* values and log_2_foldchange values output from DESeq2. MA plots were constructed based on log_2_foldchange values and log2basemean values. Read counts were normalized in DESeq2 using the median of ratios method which accounted for sequencing depth and RNA composition.

#### Venn diagram

Venn diagrams were plotted using ggvenn function to overlap differentially expressed genes (DEGs) from different comparisons. DEGs were extracted using a cutoff of adjusted *p* values < 0.05.

#### Heatmap

Heatmaps were plotted using pheatmap package (version 1.0.13) (Kolde, 2025) with z-score normalized read counts of the union of DEGs across all conditions. Means of different biological replicates were computed and standard deviation of the means were computed to select genes with high variance. Top 3000 genes with highest standard deviation before z-score normalization were extracted for heatmap. Selected DEGs were clustered based on euclidean distance computed between each gene using hierarchical clustering by Ward.D2 method.

#### Gene Ontology and pathway analysis

Gene ontology analysis and pathway enrichment analysis were performed using Flymine (Lyne et al., 2007). All expressed genes were used as background. Redundant GO terms were removed using Revigo (Supek et al., 2011).

#### Selection of heterochromatin embedded genes

Genes with genomic positions in heterochromatin regions were considered as heterochromatin embedded genes. Heterochromatin and euchromatin border positions on each chromosome in fly heads were determined based on previous studies (Riddle et al., 2011).

### Transposable element analysis using TETranscripts

TE expression analysis was performed using TETranscripts (version 2.2.3) (Jin et al., 2015). Paired-end reads were aligned to *Drosophila melanogaster* reference genome (r6.48) using STAR (version 2.7.10a) (Dobin et al., 2013) with following settings: --sjdbOverhang 100 --winanchorMultimapNmax 200 --outFilterMultimapNmax 100 --outSAMtype BAM. TE expression was quantified from aligned reads using TETranscripts, with the following parameters to generate count tables for downstream analysis in R: --stranded reverse --mode multi --minread 1 -i 10.

### RNA extraction

Tissues (dissected brains, heads or whole bodies) were homogenized in 200μl TRIzol (Thermo Fisher Scientific, 1559026) in 1.5ml RNase-free microcentrifuge tubes (Thermo Fisher Scientific, AM12400) and samples were vortexed for 2-3sec. Additional 800μl TRIzol and 200μl chloroform (Thermo Fisher Scientific, AC423555000) was then added into the tube sequentially. Samples were mixed for 20sec by shaking vigorously, followed by leaving samples at room temperature for 3 min to allow the aqueous phase to form in the upper layer. Samples were centrifuged at 12,000g for 15 minutes at 4°C. The upper aqueous phase was transferred to new RNase-free tubes on ice. 550μl 100% ethanol was added to the sample tubes with aqueous phase and gently mixed. The mixture of aqueous phase and ethanol was transferred to Zymo spin columns plus collection tube and processed using the Zymo RNA clean & concentrator −5 kit (Zymo, R1014) based on the protocol for RNA clean-up and on-column DNaseI treatment. RNA concentration and amount was measured by Nanodrop.

### RT-qPCR

400ng of RNA samples were diluted in 10μl of H_2_O. Diluted samples were then used for cDNA reaction using High Capacity cDNA Reverse Transcription Kit (Applied Systems, Thermo Fisher Scientific, 4368814). cDNA was then diluted before real-time qPCR reactions. RT-qPCR reaction mixture was prepared using Fast SYBR Green Reagent (Applied System, Thermo Fisher Scientific, 4385612), with forward and reverse primers for genes of interest and DEPC-treated water. Mixtures were aliquoted into designated wells of 384-well plate (Applied System, 4309849), and then cDNA were aliquoted into designated wells. The 384-well plate was sealed and centrifuged at 4000 rpm for 5 min at 4°C before being loaded into Applied Biosystems ViiA7 machines. Samples and primers were assigned to each well of the plate per experiment design. The reactions were run using the default method. Relative expression was determined using ΔΔCT method. For each sample, mean CT values were computed from 2-3 technical replicates. ΔCT was calculated relative to the housekeeping gene β-Tubulin. ΔΔCT was computed as fold change relative to the control group in the experiment. All primers were BLAST tested against genome to confirm primer specificity and overlaps with RNAi construct sequences. All primers were validated using serial dilution curve and melt curve. See Supplementary Table 3 for primer information.

### Western Immunoblots

Tissues (dissected brains or heads) were homogenized in 1x LDS sample buffer. For 1ml 1x LDS sample buffer: 250μl 4x NuPAGE LDS sample buffer (Invitrogen, Thermo Fisher Scientific, NP0007), 725μl milliQ water, 25μl 2-Mercaptoethanol (Sigma-Aldrich, M6250). 10 brains or heads were prepared for each biological replicate sample. For brain samples, 5μl 1x LDS sample buffer was added per brain; for head samples, 7.5μl 1x LDS sample buffer was added per head. Homogenized samples were vortexed for 5sec followed by incubation at 95°C for 5min. Electrophoresis was set up using Invitrogen Xcell SureLock mini-cell module (Invitrogen, Thermo Fisher Scientific, EI0001) with NuPAGE Novex 4-12% Bis-Tris Protein Gel, 1.0mm, 15 well (Invitrogen, Thermo Fisher Scientific, NP0323BOX). 1x MES SDS running buffer was prepared and added into the module. For 1L 1x MES buffer: 50ml 20x NuPAGE MES SDS running buffer (Invitrogen, Thermo Fisher Scientific, NP0002), 950ml milliQ water. Ladder (Thermo Fisher Scientific, PI26619) and samples were loaded to the well (5μl/lane) per experiment design. Gel electrophoresis was performed using a constant voltage of 120V for 90min. Transfer buffer was prepared and pre-chilled at 4°C before transfer experiment. For 1L transfer buffer, 200ml methanol (Thermo Fisher Scientific, BP1105-4), 20ml 50x Dunn Carbonate Transfer buffer (For 1L, 15.9g Na_2_CO_3_, 42g NAHCO_3_ and 800ml milliQ to dissolve) and 780ml milliQ were used. A transfer sandwich was prepared with sponges, filter papers, and protein gels and nitrocellulose membrane (Bio-rad, 1620115) and was inserted into a cassette of Mini Trans-Blot Cell (Bio-rad, 1703930) filled with pre-chilled transfer buffer. The transfer setup was moved into a casserole plate filled with ice. Protein samples were transferred overnight at 4°C from protein gel to nitrocellulose membrane using a constant current of 90mA for 17h. The membrane was blocked in 5% non-fat dry milk (LabScientific, M-0841) in Tris-buffered saline with 0.1% Tween20 (TBST, Sigma Aldrich, T9039-10PAK) for 1h and washed with TBST for 5min 3 times. Membrane was incubated overnight with primary antibodies with blocking buffer at 4°C. After being washed with TBST for 10 min 3 times, membrane was incubated with HRP-conjugated secondary antibodies for 1-2h at room temperature in blocking buffer. Membrane was washed for 5min 3 times in TBST. Signals of protein bands were developed using ECL prime (Cytivia, RPN2232) and detected using Amersham Imager 600. When multiple proteins of interest had similar molecular weights and were difficult to be separated by cutting the membrane, primary/secondary antibodies for one protein would be stripped using hydrogen peroxide (H_2_O_2_, Sigma Aldrich, H1009) and re-probed. Briefly, developed membranes were washed in TBST for 5min 3 times. 30% of H_2_O_2_ were added to the membrane, and the membrane was incubated in oven at 37°C for 20min. After incubation, membranes were washed again using TBST for 5 min for 3 times. The membrane was blocked in 5% non-fat milk in TBST for 1h and incubated with primary and secondary antibody same as the procedures described above. See Supplementary Table 4 for antibody information.

### 3TC treatment

For 3TC (Lamivudine, Sigma-Aldrich, PHR1365) treatment, 3TC food was prepared by pipetting 100μL 0.23mg/ml 3TC in milliQ water onto fly food. For the control, 100μL milliQ water was pipetted onto fly food. Both 3TC food and control food were allowed to dry for 24h on the orbit shaker.

### Quantification and statistical analysis

RNA-seq data pre-processing (trimming, alignment and read counting) was performed using bash. All other statistical analyses and data visualization were conducted in R (RStudio). The statistical tests used for each experiment are specified in the corresponding figure legends. Comparisons between two groups were assessed using unpaired two-tailed t-tests. For experiments involving more than two groups, one-way ANOVA was performed followed by Tukey’s post hoc test for all-pairwise comparisons. Two-way ANOVA was used when evaluating the influence of two independent factors. Fisher’s exact test was performed for categorical comparisons in enrichment analysis. The significance of overlaps in Venn diagrams was assessed using a hypergeometric test. All statistical tests are included in Supplementary Table 5.

## Data availability

The raw and processed sequencing data generated in this study have been deposited in Gene Expression Omnibus under accession code GSE342580. The gene lists generated from differential expression analysis are included in this published article in supplementary data. Additional data that support the findings of this study are available from corresponding author upon reasonable request.

## Declaration of generative AI and AI-assisted technologies in the manuscript preparation process

During the preparation of this work, the author(s) used ChatGPT for partial polishing of the main text. The author(s) reviewed and edited the output as needed and take full responsibility for the content of the published article.

---

**Supplementary Figure 1.**
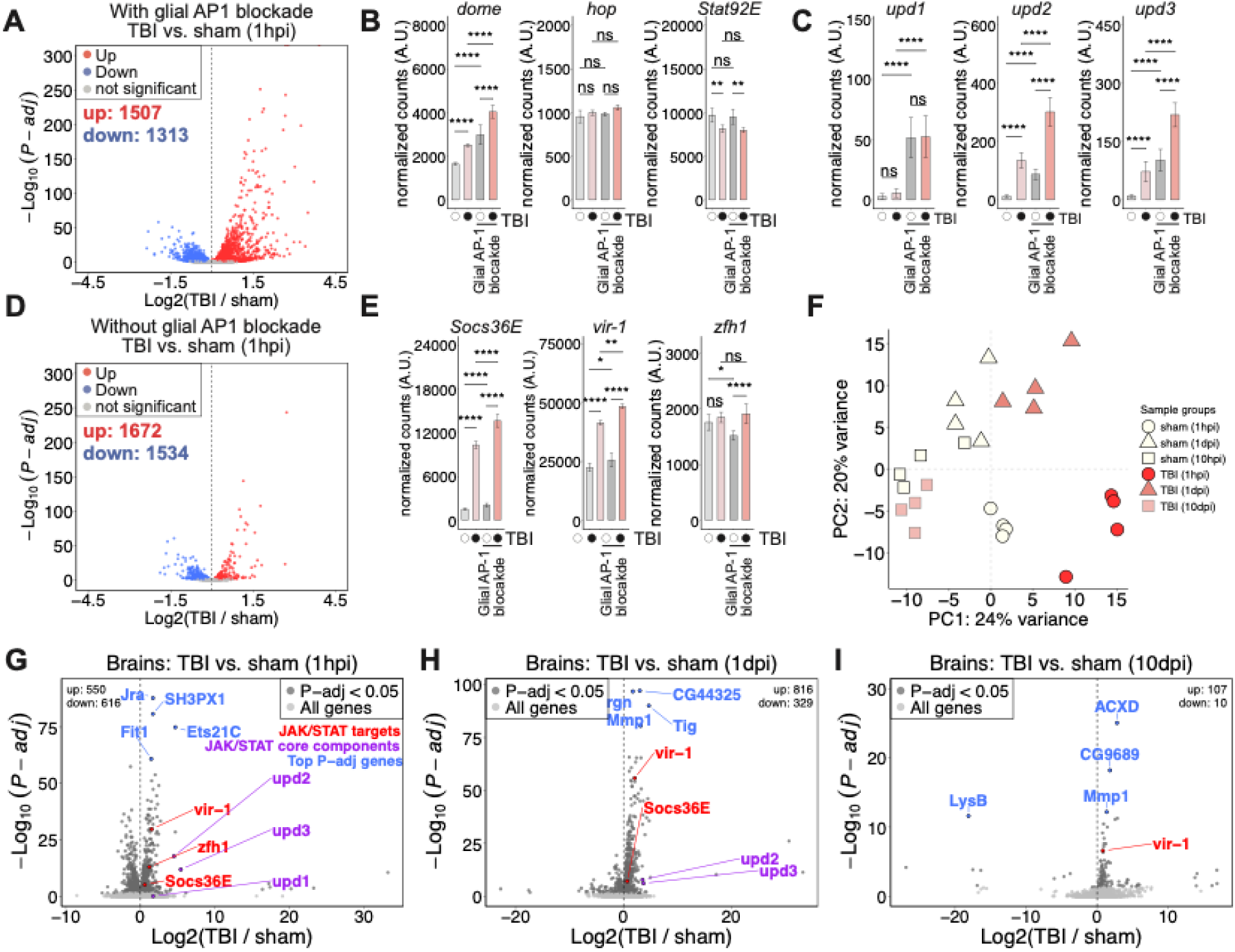
JAK/STAT transcriptional responses acutely post TBI following glial AP-1 blockade. A. Volcano plot showing transcriptomic changes of *Drosophila* heads subjected with sham versus dTBI injury with glial AP-1 blockade through upregulation of *puckered*. Plot shows *repo*GS>*UAS-puckered* (treated with RU) heads subjected with sham versus dTBI injury. Significantly upregulated and downregulated genes in brains with dTBI are highlighted in red and blue respectively. B. Normalized RNA-seq read counts of JAK/STAT pathway core components (*dome*, *hop*, *Stat92E*) in *Drosophila* heads subjected with sham versus dTBI injury with or without glial AP-1 blockade. \*\*\*\**p* < 0.0001, \*\**p* < 0.01. Statistical analysis from RNA-seq differential expression analysis. For *dome* read counts, from left to right comparisons: *p* = 1.38E-11, *p* = 5.84E-22, *p* = 2.49E-14, *p* = 1.77E-06. For *hop* read counts, from left to right comparisons: *ns,* not significant. For *Stat92E* read counts, from left to right comparisons: *p* = 0.0021, ns not significant, *p* = 0.0019. C. Normalized RNA-seq read counts of JAK/STAT ligands (*upd1, upd2, upd3*) in *Drosophila* heads subjected with severe sham versus dTBI injury with or without glial AP1 blockade. \*\*\*\**p* < 0.0001. Statistical analysis from RNA-seq differential expression analysis. For *upd1* read counts, from left to right comparisons: *ns*, not significant, *p* = 9.36E-12, *p* = 9.97E-11. For *upd2* read counts, from left to right comparisons: *p* = 5.25E-35, *p* = 9.14E-23, *p* = 1.63E-08, *p* = 7.25E-21. For *upd3* read counts, from left to right comparisons: *p* = 2.65E-16, *p* = 1.12E-21, *p* = 1.29E-08, *p* = 5.26E-05. D. Volcano plot showing transcriptomic changes of *Drosophila* heads subjected with sham versus severe dTBI injury without glial AP-1 blockade through upregulation of *puckered*. Plot shows *repo*GS>*UAS-puckered* (treated with vehicle) heads subjected with sham versus dTBI injury. Significantly upregulated and downregulated genes in brains with dTBI are highlighted in red and blue respectively. E. Normalized RNA-seq read counts of JAK/STAT pathway target genes (*Socs36E*, *vir-1*, *zfh1*) in *Drosophila* heads subjected with sham versus dTBI injury with or without glial AP-1 blockade. \*\*\*\**p* < 0.0001, \**p* < 0.05. Statistical analysis from RNA-seq differential expression analysis. For *Socs36E* read counts, from left to right comparisons: *p* = 9.94E-244, *p* = 2.08E-06, *p* = 8.23E-06, *p* = 2.75E-243. For *vir-1* read counts, from left to right comparisons: *p* = 2.03E-35, *p* = 0.0268, *p* = 0.0071, *p* = 1.81E-38. For *zfh1* read counts, from left to right comparisons: ns not significant, *p* = 0.0225, *p* = 5.16E-05. F. Principal component analysis of wild-type (*w^1118^*) *Drosophila* brain samples collected at 1 hour, 1 day and 10 days post sham or severe dTBI injury. Each point represents one biological replicate. G. Volcano plots showing transcriptomic changes of wild-type (*w^1118^*) *Drosophila* heads 1hr post sham versus dTBI injury. JAK/STAT pathway transcriptional targets, core components and top genes with lowest adjusted P-value are highlighted. H. Volcano plots showing transcriptomic changes of wild-type (*w^1118^*) *Drosophila* heads 1d post sham versus dTBI injury. JAK/STAT pathway transcriptional targets, core components and top genes with lowest adjusted P-value are highlighted. I. Volcano plots showing transcriptomic changes of wild-type (*w^1118^*) *Drosophila* heads 10d post sham versus dTBI injury. JAK/STAT pathway transcriptional targets, core components and top genes with lowest adjusted P-value are highlighted.

**Supplementary Figure 2.**
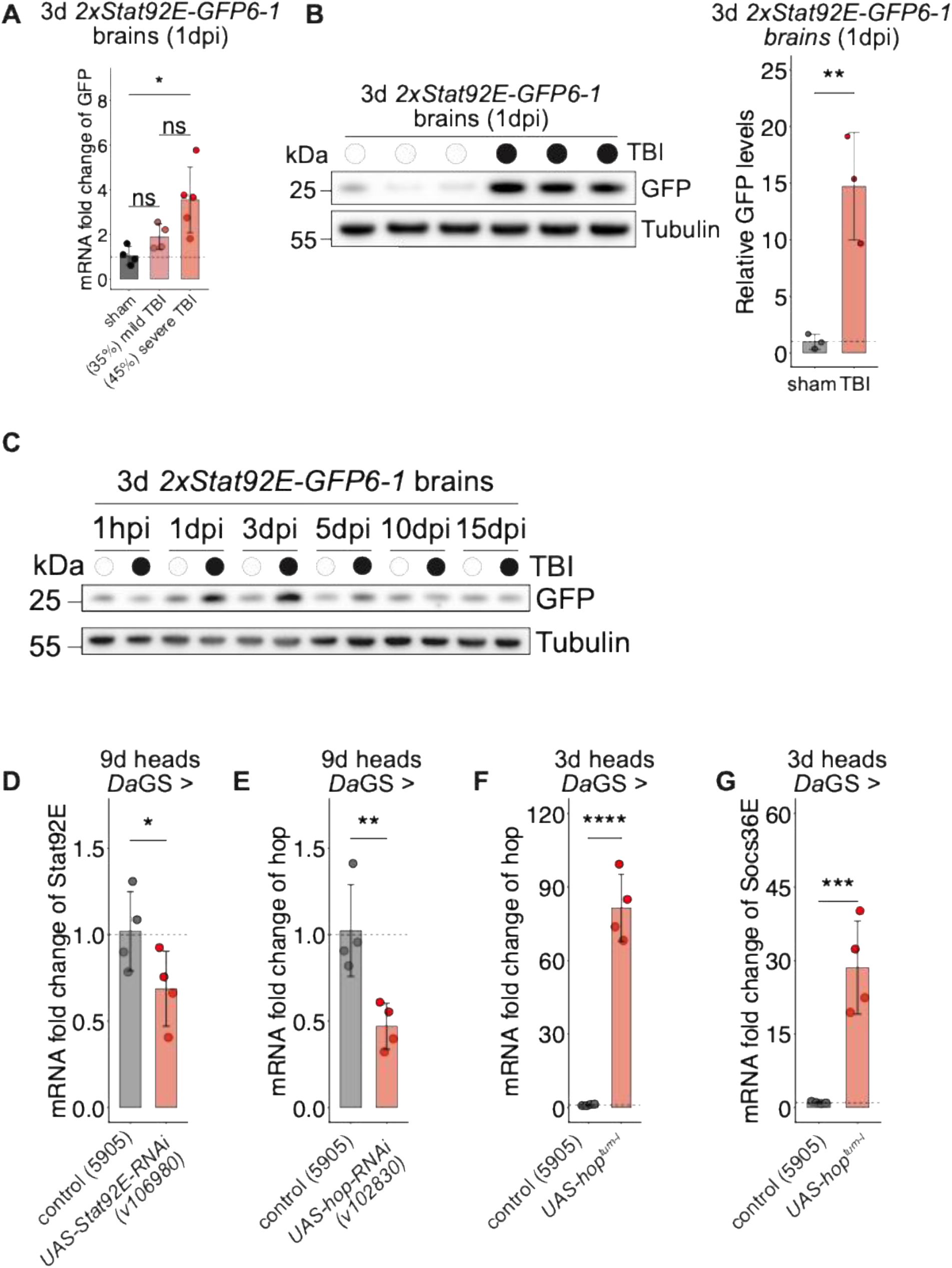
Validation of the alternative JAK/STAT reporter lines and knockdown or upregulation line of JAK/STAT components. A. Relative expression of GFP mRNA levels measured by RT-qPCR in *2xStat92E-dGFP6-1* brains dissected 1 day after sham, mild dTBI (35% head compression), and severe dTBI (45% head compression). Each point represents one biological replicate (15 brains); n = 5 biological replicates/condition. \**p* < 0.05. One-way ANOVA with Tukey’s test, *p* = 0.0115. B. Immunoblot (left) and quantification (right) of GFP protein levels in *2xStat92E-dGFP6-1 Drosophila* brains dissected at 1d post sham or dTBI injury. n = 10 brains/biological replicate; n = 3 biological replicates/condition. \*\**p* < 0.01. Unpaired two-tailed Student’s t-test. *p* = 0.0078. C. Immunoblot of GFP protein levels in *2xStat92E-dGFP6-1 Drosophila* brains dissected at 1hr, 1d, 3d, 5d,10d and 15d post sham or dTBI injury. n = 10 brains/biological replicate. D. Relative mRNA expression of *Stat92E* by RT-qPCR in *Drosophila* heads with ubiquitous knockdown of *Stat92E*. Each point represents one biological replicate (15 heads); n = 4 biological replicates/condition. \**p* < 0.05. Unpaired one-tailed Student’s t-test. *p* = 0.04. E. Relative mRNA expression of *hop* by RT-qPCR in *Drosophila* heads with ubiquitous knockdown of *hop*. Each point represents one biological replicate (15 heads); n = 4 biological replicates/condition. \*\**p* < 0.01. Unpaired one-tailed Student’s t-test. *p* = 0.0049. F. Relative mRNA expression of *hop[tum-l]* by RT-qPCR in *Drosophila* heads with ubiquitous upregulation of *hop^tum-l^*. Each point represents one biological replicate (15 heads); n = 4 biological replicates/condition. \*\*\*\**p* < 0.0001. Unpaired one-tailed Student’s t-test. *p* = 1.2E-05. G. Relative mRNA expression of *Socs36E* by RT-qPCR in *Drosophila* heads with ubiquitous upregulation of *hop^tum-l^*. Each point represents one biological replicate (15 heads); n = 4 biological replicates/condition. \*\*\**p* < 0.001. Unpaired one-tailed Student’s t-test. *p* = 5.7E-04.

**Supplementary Figure 3.**
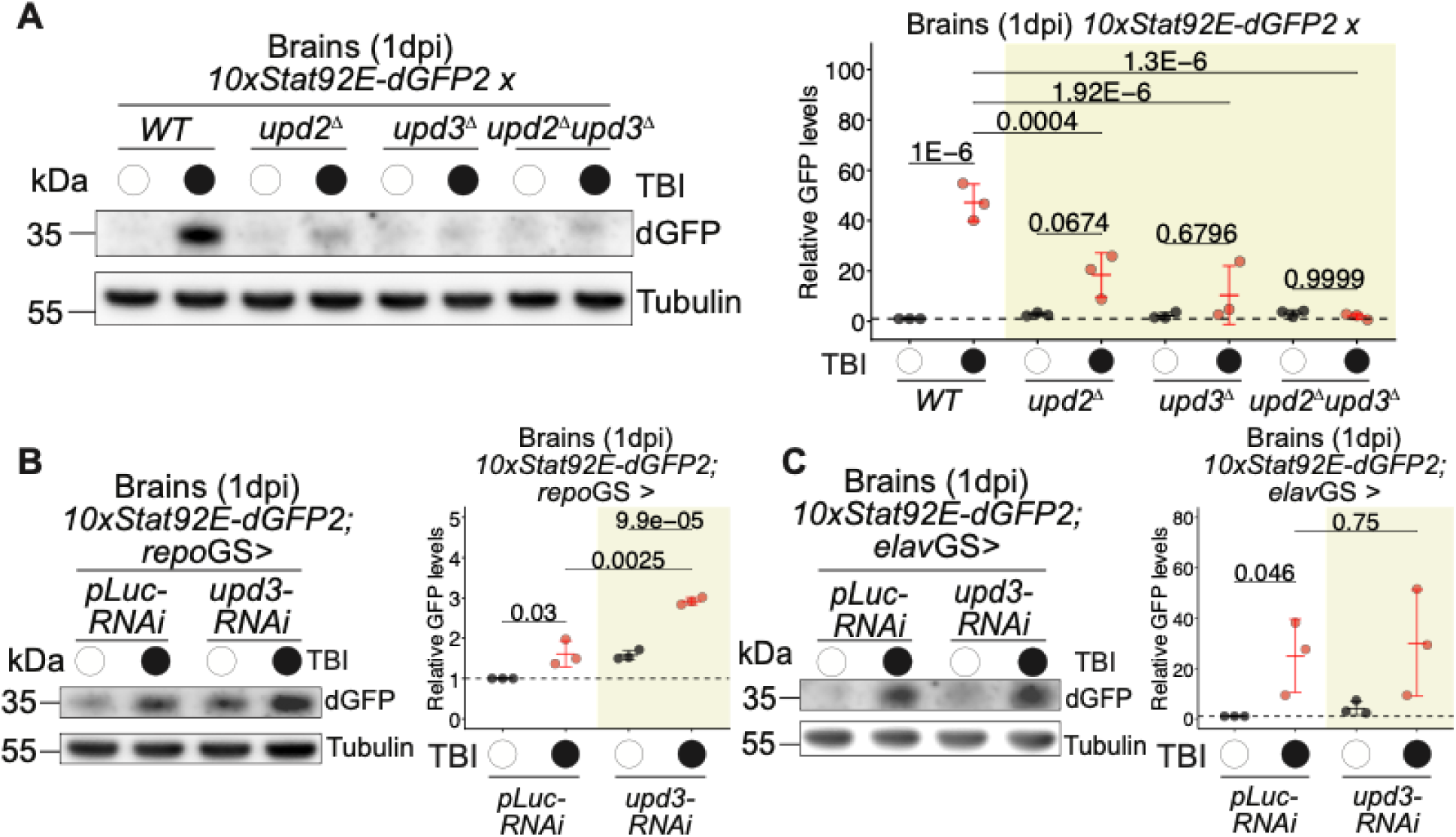
Glial JAK/STAT pathway is activated by upd3 non-autonomously. A. Immunoblot (left) and quantification (right) of GFP protein levels from JAK/STAT reporter *10xStat92E-dGFP2* brains with deletion of *upd2*, *upd3* or both. Brains were dissected 1 day post sham or dTBI injury. Each point represents one biological replicate (10 brains); n = 3 biological replicates/condition. Two-way ANOVA with Tukey’s test, interaction *p* = 1.81E-05. B. Immunoblot (left) and quantification (right) of GFP protein levels from JAK/STAT reporter *10xStat92E-dGFP2* brains with or without glial *upd3* knockdown. Brains were dissected 1 day post sham or dTBI injury. Each point represents one biological replicate (10 brains); n = 3 biological replicates/condition. Two-way ANOVA with Tukey’s test, interaction *p* = 0.00738. C. Immunoblot (left) and quantification (right) of GFP protein levels from JAK/STAT reporter *10xStat92E-dGFP2* brains with or without neuronal *upd3* knockdown. Brains were dissected 1 day post sham or dTBI injury. Each point represents one biological replicate (10 brains); n = 3 biological replicates/condition. Two-way ANOVA with Tukey’s test, interaction *p* = 0.9056.

**Supplementary Figure 4.**
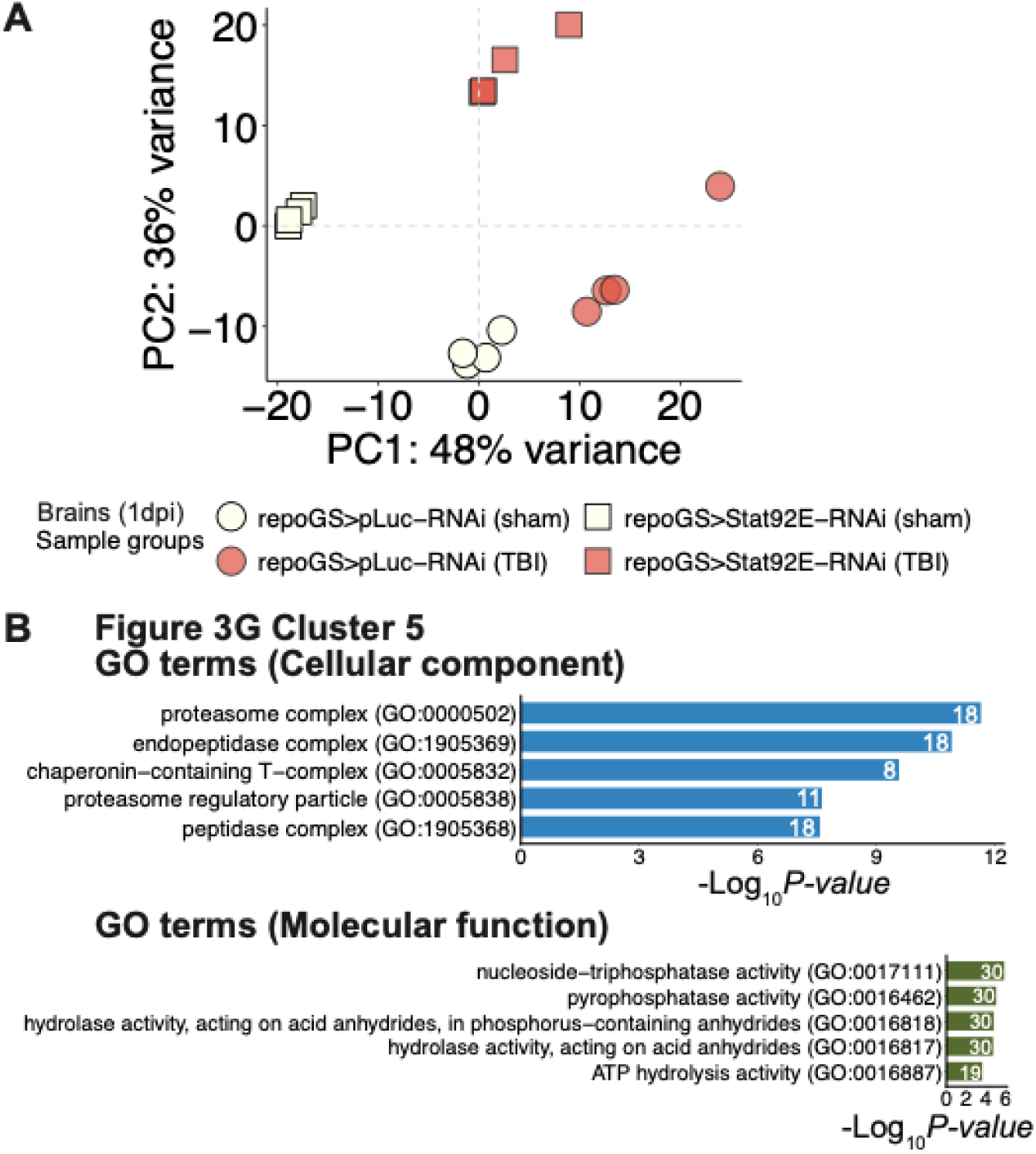
Transcriptomic analysis of glial *Stat92E* dependent gene expression post dTBI. A. Principal component analysis of RNA-seq samples generated from *Drosophila* brains with (RU486) or without (vehicle) *Stat92E* knockdown in glia 1d post sham or dTBI injury. Each point represents one biological replicate. B. GO terms (Cellular component and molecular function) enrichment of the genes in cluster 5 of Fig. 3G (upregulated by dTBI and downregulated by glial *Stat92E* knockdown).

**Supplementary Figure 5.**
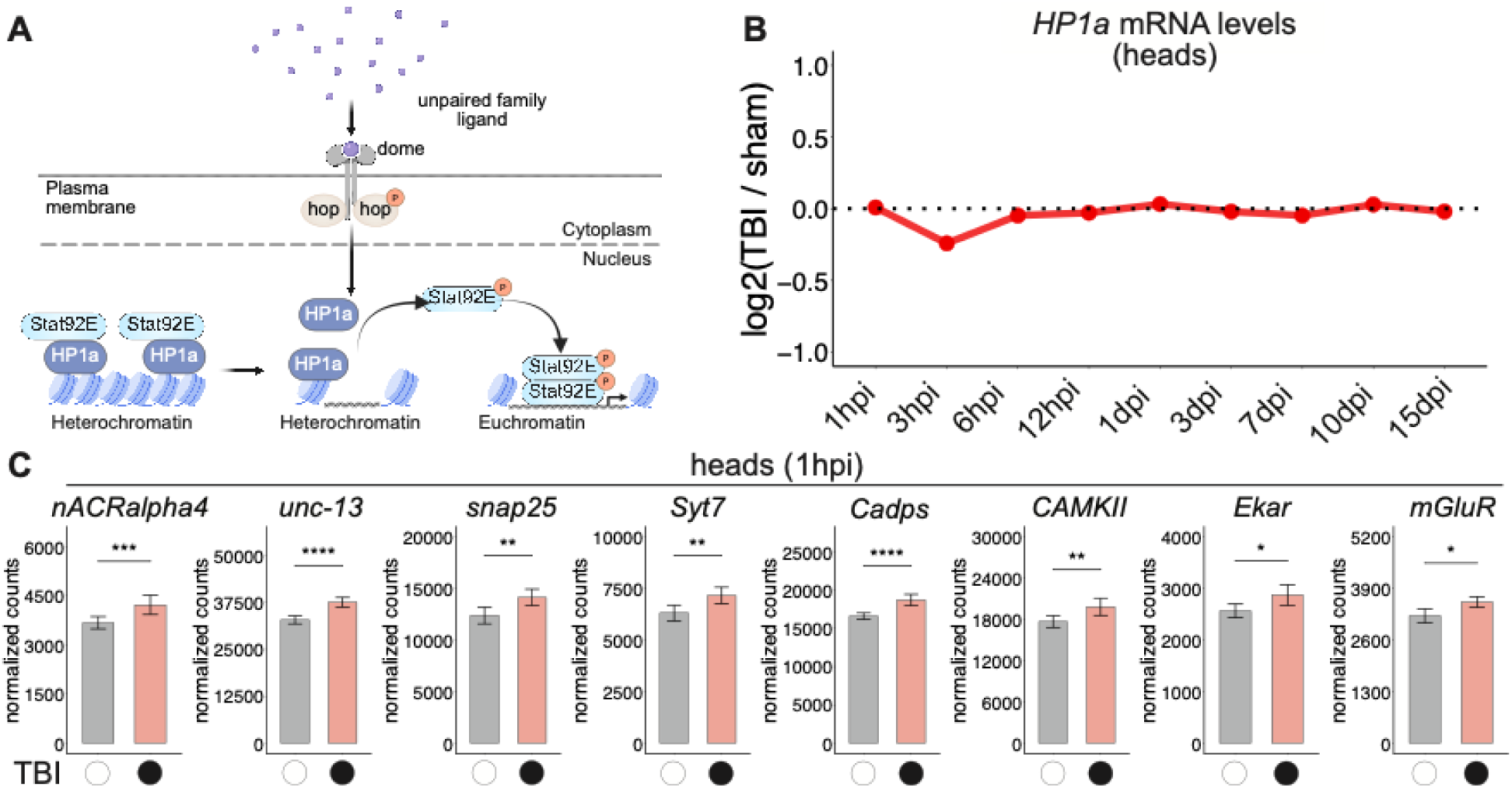
Non-canonical JAK/STAT pathway and heterochromatin dysregulation. A. Model of non-canonical JAK/STAT pathway. B. Log2fold change (dTBI versus sham) of *HP1a* mRNA levels 1hr, 3hr, 6hr, 12hr, 1d, 3d, 7d, 10d and 15d post dTBI. C. Normalized RNA-seq read counts of heterochromatin embedded genes (*nACRalpha4*, *unc-13*, *snap25, Syt7, Cadps, CAMKII, Ekar, mGluR*) in *Drosophila* heads subjected with sham versus dTBI injury. \*\*\*\**p* < 0.0001, \*\*\**p* < 0.001, \*\**p* < 0.01*, *p* < 0.05. Statistical analysis from RNA-seq differential expression analysis. For *nACRalph4* read counts, *p* = 0.0019. For *unc-13* read counts, *p* = 9.34E-08. For *Snap25*, read counts, *p* = 0.0013. For *Syt7* read counts, *p* = 0.0029. For *Cadps* read counts, *p* = 8.55E-06. For *CAMKII* read counts, *p* = 0.0038. For *Ekar* read counts, *p* = 0.0321. For *mGluR* read counts, *p* = 0.0127.

**Supplementary Figure 6.**
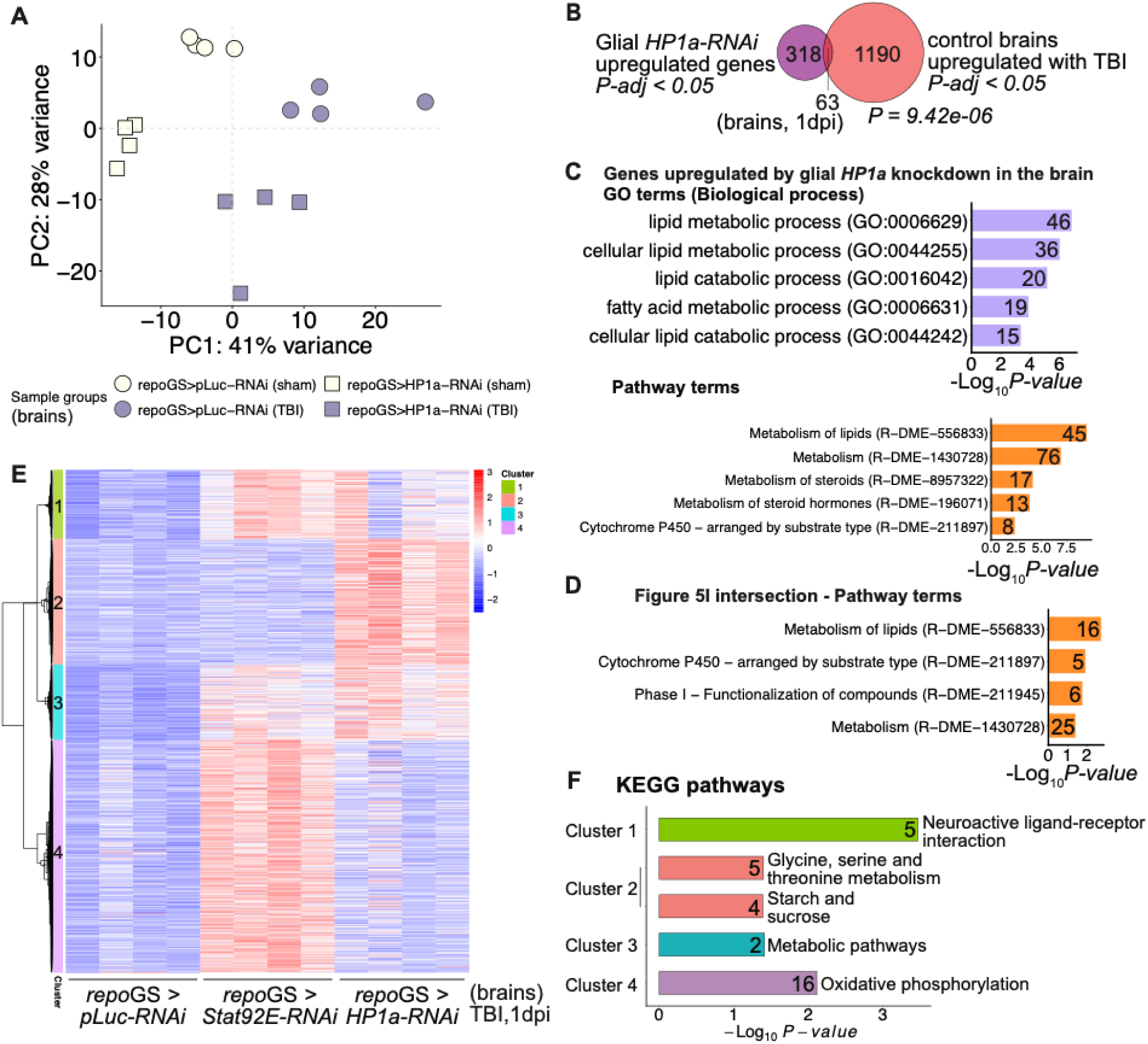
Shared and distinct transcriptional programs regulated by glial *Stat92E* and *HP1a*. A. Principal component analysis of RNA-seq samples generated from *Drosophila* brains with (RU486) or without (vehicle) *HP1a* knockdown in glia 1d post sham or dTBI injury. Each point represents one biological replicate. B. Venn diagram showing the overlap between genes upregulated with glial *HP1a knockdown* (*repo*GS>*HP1a-RNAi versus pLuc-RNAi*, 10d) and genes upregulated with TBI (dTBI versus sham, *repo*GS>*pLuc-RNAi*). Hypergeometric test. C. GO and pathway terms of the genes upregulated by glial *HP1a* knockdown in *Drosophila* brains. D. Pathway terms enrichment of overlapped genes in Venn Diagram of Fig. 5I. E. Heatmap showing hierarchical clustering of z-score normalized gene expression counts of the intersection of genes upregulated by glial *Stat92E* knockdown and glial *HP1a* knockdown. F. KEGG pathway terms enrichment of genes in 4 different clusters of **Sup** Fig. 6E.

**Supplementary Figure 7.**
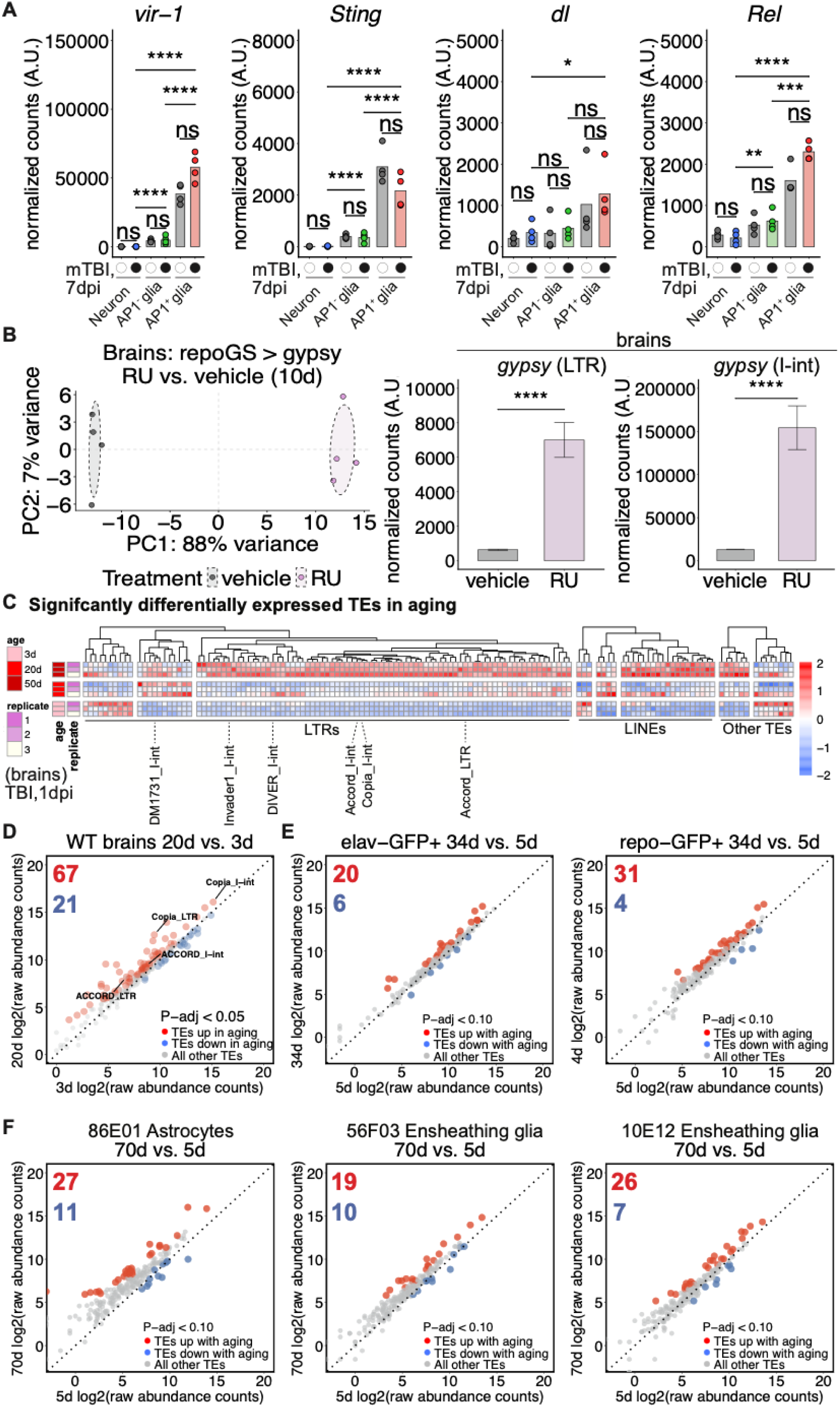
Inflammatory gene expression following TBI and transposable element dysregulation in aging *Drosophila* brains. A. Normalized RNA-seq read counts of inflammatory genes (*vir-1*, *Sting*, *Rel*, *dl*) in FACS sorted cell population (neuron, AP1^-^ glia, AP1^+^ glia) within fly brains 7 days post mild TBI versus sham injury. \*\*\*\**p* < 0.0001, \*\*\**p* < 0.001, \*\**p* < 0.01, \**p* < 0.05. Statistical analysis from RNA-seq differential expression analysis. For *vir-1* read counts, from left to right comparisons, *p* = 4.98E-28, *p* = 2.32E-77, *p* = 1.59E-12. For *Sting* read counts, from left to right comparisons, *p* = 4.17E-17, *p* = 1.5E-44, *p* = 1.57E-07. For *dl* read counts, *p* = 0.0374. For *Rel* read counts, from left to right comparisons, *p* = 0.0067, *p* = 1.40E-13, *p* = 1.1067E-4. B. (Left) Principal component analysis of RNA-seq samples generated from *Drosophila* brains with (RU486) or without (vehicle) upregulation of *gypsy* in glia. Each point represents one biological replicate. (Right) Normalized RNA-seq read counts of gypsy_LTR or gypsy_I-int) in Drosophila brains with or without glial *gypsy* upregulation. \*\*\*\**p* < 0.0001. Statistical analysis from RNA-seq differential expression analysis. For *gypsy* (LTR), *p* = 2.04E-244. For *gypsy* (I-int), *p* = 1.57E-259. C. Transposable element transcripts that are significantly differentially expressed in *w^1118^* fly brains with aging (50 days old and 20 days old versus 3 days old). D. Scatterplot of differentially expressed transposable elements in wild-type (*w^1118^*) *Drosophila* brains with aging comparing 20 days old samples versus 3 days old samples. Significantly upregulated and downregulated TEs are highlighted in red and blue respectively. E. Scatterplot of differentially expressed transposable elements in *elav*-GFP^+^ cells (left) or *repo*-GFP^+^ cells (right) with aging comparing 34 days old samples versus 5 days old samples. Significantly upregulated and downregulated TEs are highlighted in red and blue respectively. F. Scatterplot of differentially expressed transposable elements in 86E01-GFP^+^ cells (left), 56F03-GFP^+^ (middle) or *10E12*-GFP^+^ cells (right) with aging comparing 70 days old samples versus 5 days old samples. Significantly upregulated and downregulated TEs are highlighted in red and blue respectively.

**Supplementary Figure 8.**
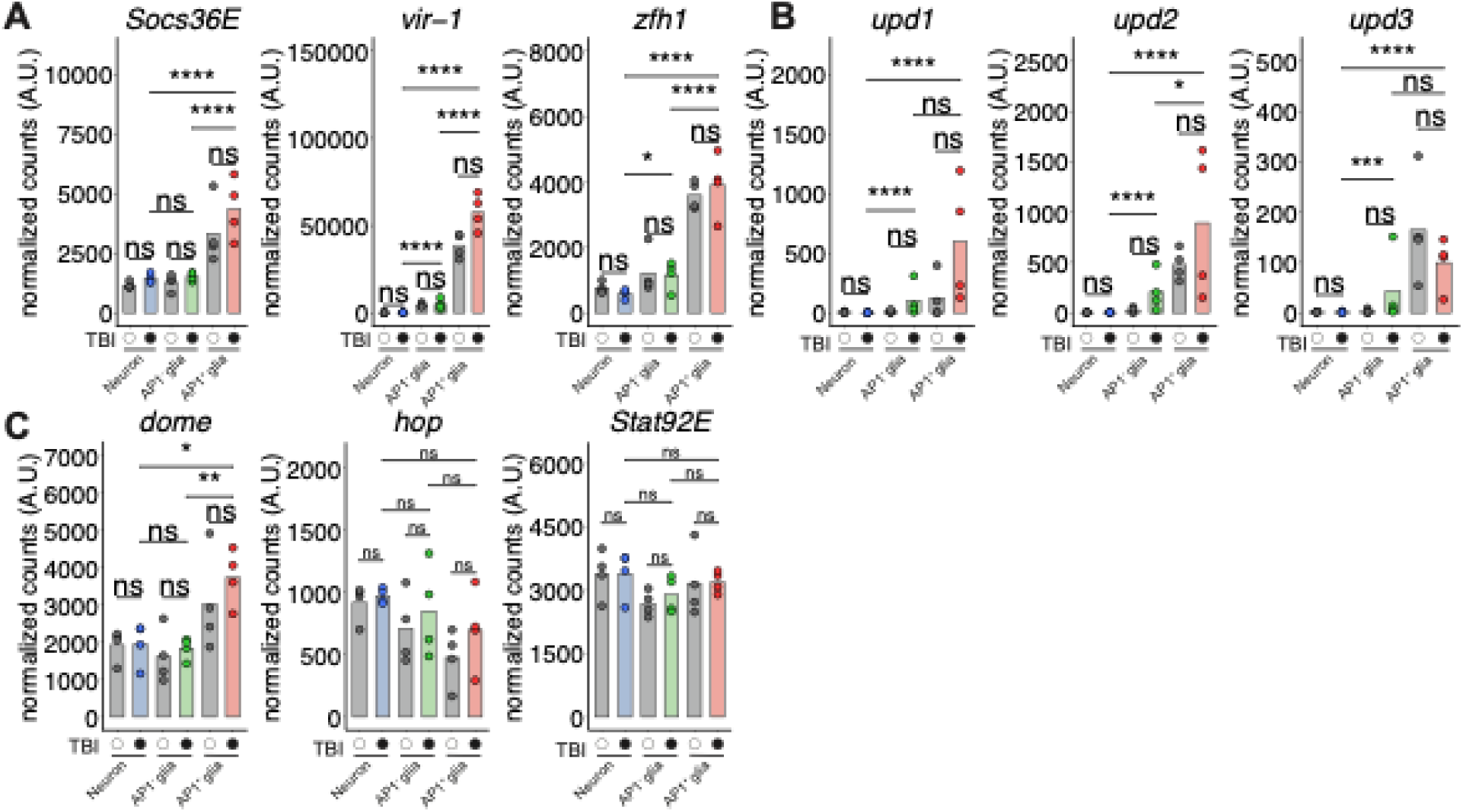
Gene expression levels of JAK/STAT target genes and components in senescent glia, non-senescent glia and neurons. A. Normalized RNA-seq read counts of JAK/STAT target genes (*Socs36E*, *vir-1*, *zfh1*) in FACS sorted cell population (neuron, AP1^-^ glia, AP1^+^ glia) within fly brains 7 days post mild TBI versus sham injury. \*\*\*\**p* < 0.0001, \*\*\**p* < 0.001, \*\**p* < 0.01*, *p* < 0.05. Statistical analysis from RNA-seq differential expression analysis. For *Socs36E* read counts, from left to right comparisons, *p* = 1.23E-08, *p* = 1.49E-07. For *vir-1* read counts, from left to right comparisons, *p* = 4.98E-28, *p* = 2.32E-77, *p* = 1.59E-12. For *zfh1* read counts, *p* = 0.0220, *p* = 3.16E-14, *p* = 2.31E-06. B. Normalized RNA-seq read counts of JAK/STAT pathway ligands (*upd1*, *upd2*, *upd3*) in FACS sorted cell population (neuron, AP1^-^ glia, AP1^+^ glia) within fly brains 7 days post mild TBI versus sham injury. \*\*\*\**p* < 0.0001, \*\*\**p* < 0.001, \*\**p* < 0.01*, *p* < 0.05. Statistical analysis from RNA-seq differential expression analysis. For *upd1* read counts, from left to right comparisons, *p* = 4.7E-05, *p* = 2.05E-10. For *upd2* read counts, from left to right comparisons, *p* = 3.0E-09, *p* = 7.35E-18, *p* = 0.0239. For *upd3* read counts, *p* = 1.58E-04, *p* =2.29E-07. C. Normalized RNA-seq read counts of JAK/STAT pathway components (*dome*, *hop*, *Stat92E*) in FACS sorted cell population (neuron, AP1^-^ glia, AP1^+^ glia) within fly brains 7 days post mild TBI versus sham injury. \*\*\*\**p* < 0.0001, \*\*\**p* < 0.001, \*\**p* < 0.01*, *p* < 0.05. Statistical analysis from RNA-seq differential expression analysis. For *dome* read counts, from left to right comparisons, *p* = 0.0388, *p* = 0.0084.

**Supplementary Figure 9.**
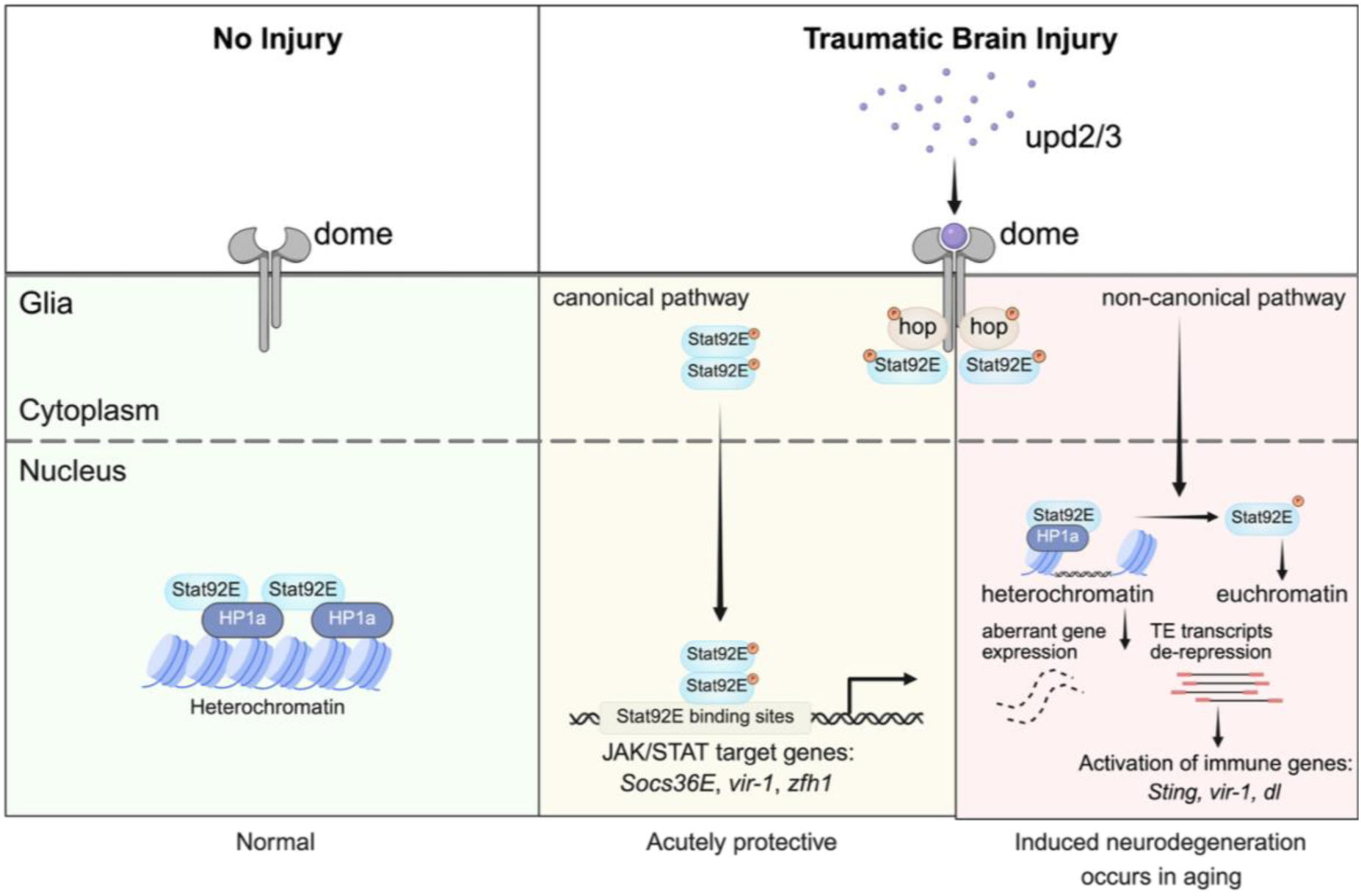
Model of glial JAK/STAT pathway in TBI and aging. Under normal conditions (left), unphosphorylated Stat92E stabilizes HP1a and contributes to heterochromatin maintenance. Following TBI (right), JAK/STAT pathway is acutely activated in glia through the domeless (*dome*) receptor and Hopscotch kinase (*hop*) due to increased levels of ligands upd2/3. The impacts of JAK/STAT activation have two facets. Through the canonical JAK/STAT pathway (middle), phosphorylated Stat92E promotes the transcription of JAK/STAT target genes including *Socs36E*, *vir-1*, and *zfh1*, contributing to the protective response to the injury. In parallel, sustained JAK/STAT activation may disrupt the association between Stat92E and HP1a through a non-canonical pathway (right), leading to HP1a loss and heterochromatin instability. These changes are associated with aberrant gene expression and de-repression of transposable elements (TE). The activation of TEs results in upregulation of immune-related genes, including *Sting*, *vir-1* and *dl*. These similar processes also occur during aging and induce neurodegeneration chronically. Figures created with BioRender.

**Supplementary table 1.**
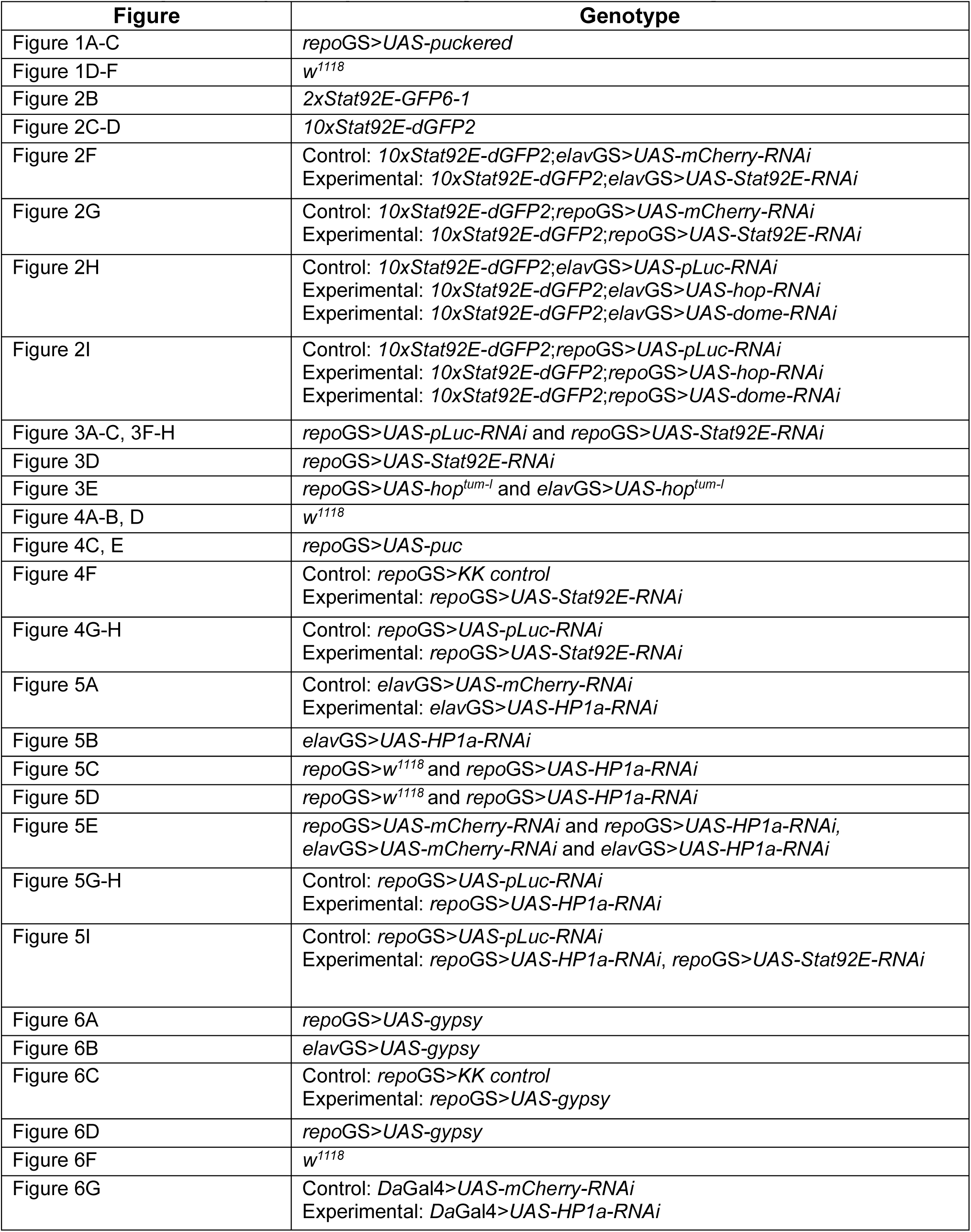
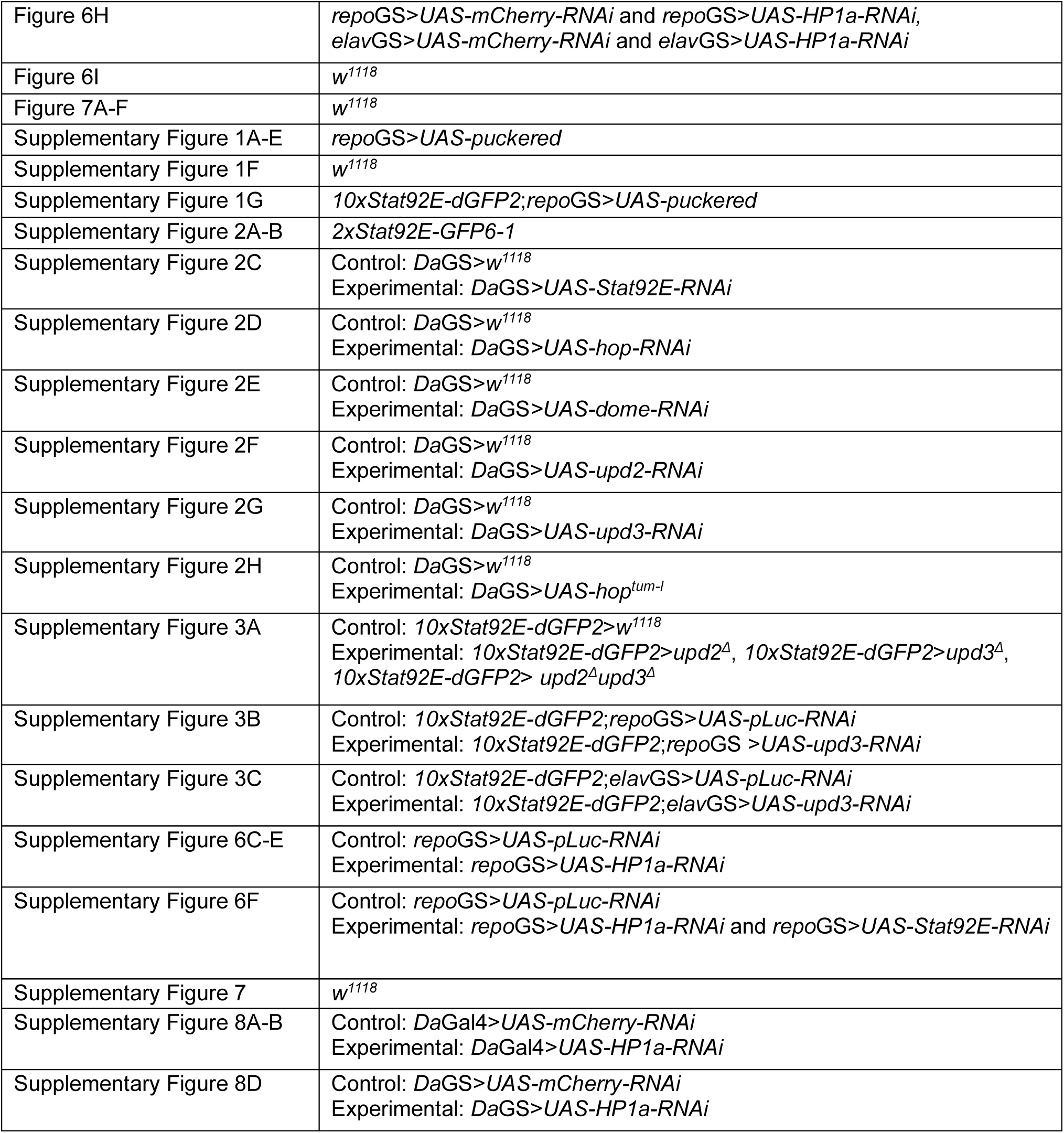
Genotypes for figures and extended figures.

**Supplementary table 2.**
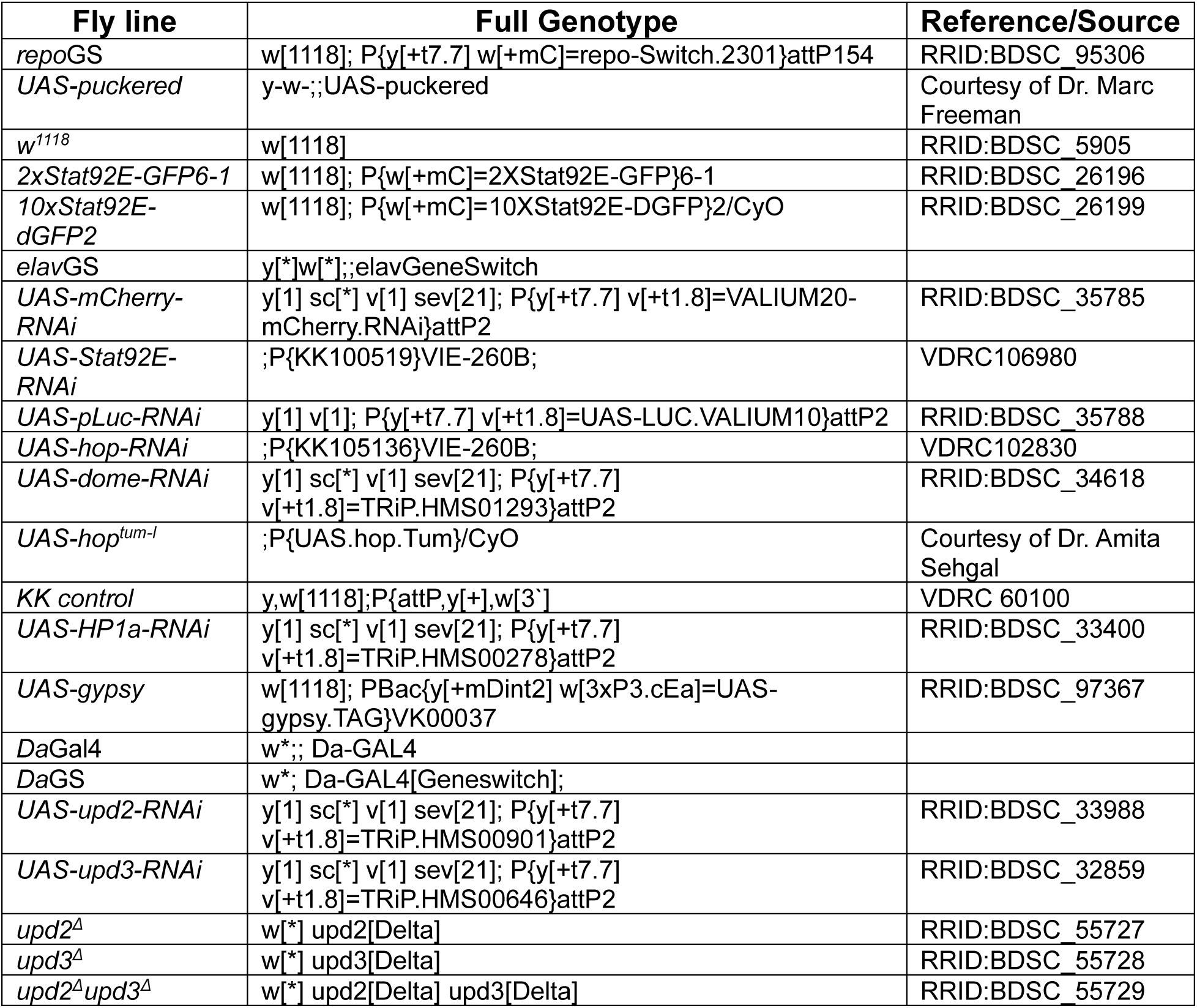
*Drosophila* genotype information.

**Supplementary table 3.**
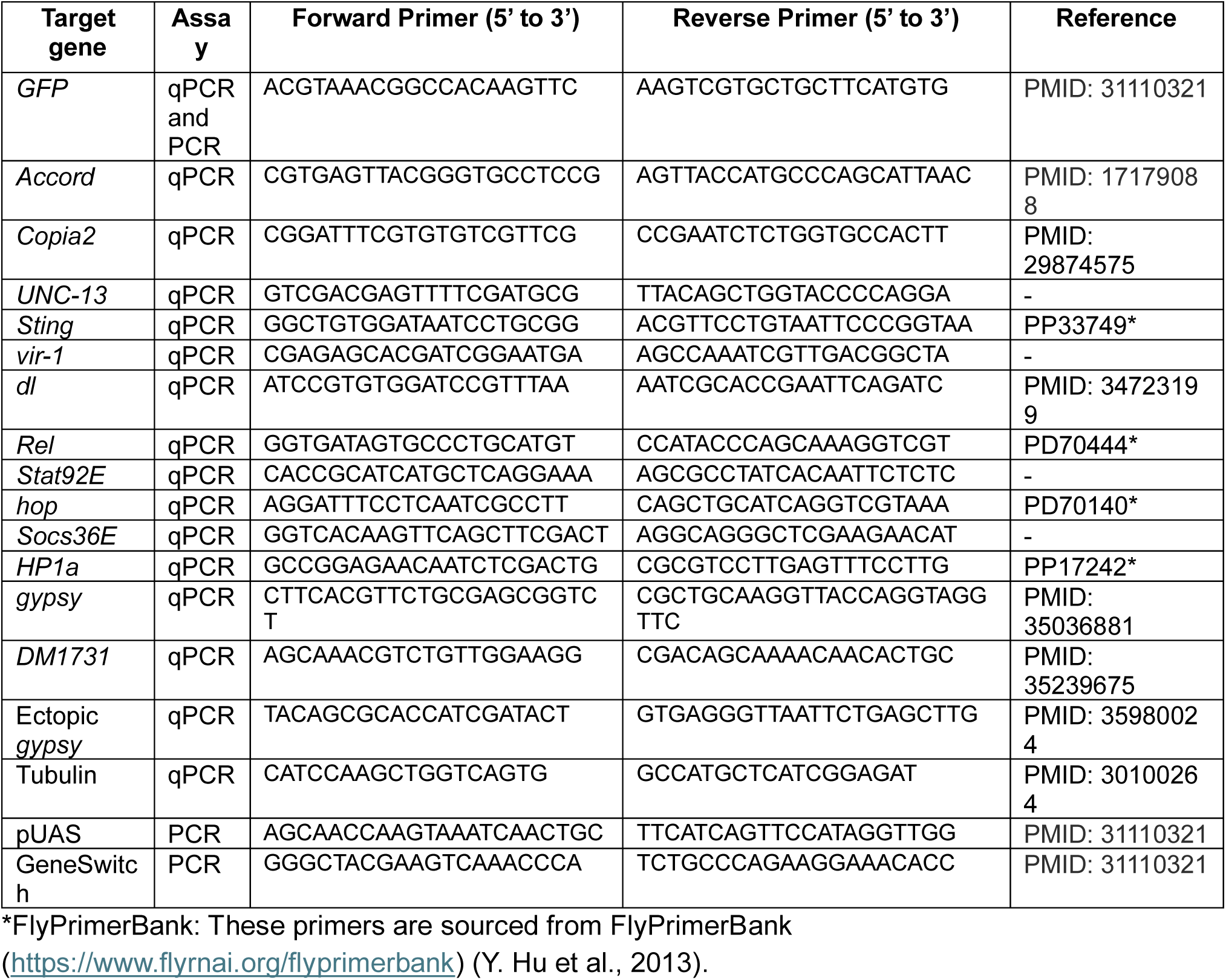
Primer information.

**Supplementary table 4.** Antibody information.

| **Antigen** | **Source** | **Catalog number** | **Western immunoblot dilution** |
|---|---|---|---|
| Primary antibody |  |  |  |
| GFP | Takara Bio JL-8 | 632380 | 1:1000 |
| HP1a | DSHB | C1A9 | 1:500 |
| gamma-H2AV | DSHB | UNC93-5.2.1-S | 1:500 |
| Tubulin | DSHB | AA4.3 | 1:5000 |
| Secondary antibody |  |  |  |
| Goat anti-mouse IgG | Jackson ImmunoResearch | 115-035-146, 153978 | 1:5000 |

## Description of Additional Supplementary Files

Supplementary Data 1: RNA-seq differential expression lists

Sheet 1: Differential expression genes in heads between dTBI and sham 1 hour post injury. Genotype is *repo*GS>*UAS-puckered*. After eclosion, flies were treated by vehicle for 5 days before injury.

Sheet 2: Differential expression genes in heads between dTBI and sham 1 hour post injury. Genotype is *repo*GS>*UAS-puckered*. After eclosion, flies were treated by RU486 for 5 days before injury.

Sheet 3: Differential expression genes in brains between dTBI and sham 1 hour post injury. Genotype is wild-type (*w^1118^*).

Sheet 4: Differential expression genes in brains between dTBI and sham 1 day post injury. Genotype is wild-type (*w^1118^*).

Sheet 5: Differential expression genes in brains between dTBI and sham 10 days post injury. Genotype is wild-type (*w^1118^*).

Sheet 6: Differential expression genes in brains between dTBI and sham 1 day post injury. Genotype is *repo*GS>*UAS-pLuc-RNAi*. After eclosion, flies were treated by RU486 for 10 days before injury.

Sheet 7: Differential expression genes in brains between dTBI and sham 1 day post injury. Genotype is *repo*GS>*UAS-Stat92E-RNAi*. After eclosion, flies were treated by RU486 for 10 days before injury.

Sheet 8: Differential expression genes in brains between glia *Stat92E* knockdown (*repo*GS>*UAS-Stat92E-RNAi*) and control (*repo*GS>*UAS-pLuc-RNAi*) under sham condition. After eclosion, flies were treated by RU486 for 10 days before injury.

Sheet 9: Differential expression genes in brains between glia *HP1a* knockdown (*repo*GS>*UAS-HP1a-RNAi*) and control (*repo*GS>*UAS-pLuc-RNAi*) under sham condition. After eclosion, flies were treated by RU486 for 10 days before injury.

Sheet 10: Differential expression genes in brains between glia *Stat92E* knockdown (*repo*GS>*UAS-Stat92E-RNAi*) and control (*repo*GS>*UAS-pLuc-RNAi*) under dTBI condition. After eclosion, flies were treated by RU486 for 10 days before injury.

Sheet 11: Differential expression genes in brains between glia *HP1a* knockdown (*repo*GS>*UAS-HP1a-RNAi*) and control (*repo*GS>*UAS-pLuc-RNAi*) under dTBI condition. After eclosion, flies were treated by RU486 for 10 days before injury.

Sheet 12: Differential expression genes in brains between aging (30d) and young (10d). Genotype is *repo*GS>*UAS-pLuc-RNAi*. After eclosion, flies were treated by RU486 for until dissection.

Sheet 13: Differential expression genes in brains between aging (30d) and young (10d). Genotype is *repo*GS>*UAS-Stat92E-RNAi*. After eclosion, flies were treated by RU486 for until dissection.

Sheet 14: Differential expression genes in brains between aging (30d) and young (10d). Genotype is *repo*GS>*UAS-HP1a-RNAi*. After eclosion, flies were treated by RU486 for until dissection.

Sheet 15: Differential expression genes in brains between glia *Stat92E* knockdown (*repo*GS>*UAS-Stat92E-RNAi*) and control (*repo*GS>*UAS-pLuc-RNAi*) at 30d old. After eclosion, flies were treated by RU486 for until dissection.

Sheet 16: Differential expression genes in brains between glia *HP1a* knockdown (*repo*GS>*UAS-HP1a-RNAi*) and control (*repo*GS>*UAS-pLuc-RNAi*) at 30d old. After eclosion, flies were treated by RU486 for until dissection.

Sheet 17: Differential expression genes in brains between glia *gypsy* upregulation (RU486 treatment) and control (vehicle treatment) at 10d old. The genotype is *repo*GS>*UAS-gypsy*. After eclosion, flies were treated by RU486 or vehicle for until dissection.

## References

Allshire, R. C., & Madhani, H. D. (2018). Ten principles of heterochromatin formation and function. Nature Reviews Molecular Cell Biology, 19(4), 229–244. 10.1038/nrm.2017.119

Amoyel, M., & Bach, E. A. (2012a). Functions of the Drosophila JAK-STAT pathway: Lessons from stem cells. JAK-STAT, 1(3), 176–183. 10.4161/jkst.21621

Amoyel, M., & Bach, E. A. (2012b). Functions of the Drosophila JAK-STAT pathway: Lessons from stem cells. JAK-STAT, 1(3), 176–183. 10.4161/jkst.21621

Asimi, V., Sampath Kumar, A., Niskanen, H., Riemenschneider, C., Hetzel, S., Naderi, J., Fasching, N., Popitsch, N., Du, M., Kretzmer, H., Smith, Z. D., Weigert, R., Walther, M., Mamde, S., Meierhofer, D., Wittler, L., Buschow, R., Timmermann, B., Cisse, I. I., … Hnisz, D. (2022). Hijacking of transcriptional condensates by endogenous retroviruses. Nature Genetics, 54(8), 1238–1247. 10.1038/s41588-022-01132-w

Bach, E. A., Ekas, L. A., Ayala-Camargo, A., Flaherty, M. S., Lee, H., Perrimon, N., & Baeg, G.-H. (2007). GFP reporters detect the activation of the Drosophila JAK/STAT pathway in vivo. Gene Expression Patterns, 7(3), 323–331. 10.1016/j.modgep.2006.08.003

Barekat, A., Gonzalez, A., Mauntz, R. E., Kotzebue, R. W., Molina, B., El-Mecharrafie, N., Conner, C. J., Garza, S., Melkani, G. C., Joiner, W. J., Lipinski, M. M., Finley, K. D., & Ratliff, E. P. (2016). Using Drosophila as an integrated model to study mild repetitive traumatic brain injury. Scientific Reports, 6(1), 25252. 10.1038/srep25252

Bell, O., Burton, A., Dean, C., Gasser, S. M., & Torres-Padilla, M.-E. (2023). Heterochromatin definition and function. Nature Reviews Molecular Cell Biology, 24(10), 691–694. 10.1038/s41580-023-00599-7

Botella José A., Kretzschmar Doris, Kiermayer Claudia, Feldmann Pascale, Hughes David A., Schneuwly Stephan, & Goldstein Lawrence W. (2003). Deregulation of the Egfr/Ras Signaling Pathway Induces Age-related Brain Degeneration in the Drosophila Mutantvap. Molecular Biology of the Cell, 14(1), 241–250. 10.1091/mbc.e02-05-0297

Brett, B. L., Gardner, R. C., Godbout, J., Dams-O’Connor, K., & Keene, C. D. (2022). Traumatic Brain Injury and Risk of Neurodegenerative Disorder. Biological Psychiatry, 91(5), 498–507. 10.1016/j.biopsych.2021.05.025

Byrns, C. N., Perlegos, A. E., Miller, K. N., Jin, Z., Carranza, F. R., Manchandra, P., Beveridge, C. H., Randolph, C. E., Chaluvadi, V. S., Zhang, S. L., Srinivasan, A. R., Bennett, F. C., Sehgal, A., Adams, P. D., Chopra, G., & Bonini, N. M. (2024). Senescent glia link mitochondrial dysfunction and lipid accumulation. Nature, 630(8016), 475–483. 10.1038/s41586-024-07516-8

Byrns, C. N., Saikumar, J., & Bonini, N. M. (2021). Glial AP1 is activated with aging and accelerated by traumatic brain injury. Nature Aging, 1(7), 585–597. 10.1038/s43587-021-00072-0

Cai, X. T., Li, H., Borch Jensen, M., Maksoud, E., Borneo, J., Liang, Y., Quake, S. R., Luo, L., Haghighi, P., & Jasper, H. (2021). Gut cytokines modulate olfaction through metabolic reprogramming of glia. Nature, 596(7870), 97–102. 10.1038/s41586-021-03756-0

Callus, B. A., & Mathey-Prevot, B. (2002). SOCS36E, a novel Drosophila SOCS protein, suppresses JAK/STAT and EGF-R signalling in the imaginal wing disc. Oncogene, 21(31), 4812–4821. 10.1038/sj.onc.1205618

Cao, Y., Chtarbanova, S., Petersen, A. J., & Ganetzky, B. (2013). Dnr1 mutations cause neurodegeneration in Drosophila by activating the innate immune response in the brain. Proceedings of the National Academy of Sciences, 110(19), E1752–E1760. 10.1073/pnas.1306220110

Casale, A. M., Liguori, F., Ansaloni, F., & Cappucci, U. (n.d.). Transposable element activation promotes neurodegeneration in a Drosophila model of Huntington’s disease.

Chang, Y.-H., & Dubnau, J. (2019). The Gypsy Endogenous Retrovirus Drives Non-Cell-Autonomous Propagation in a Drosophila TDP-43 Model of Neurodegeneration. Current Biology, 29(19), 3135–3152.e4. 10.1016/j.cub.2019.07.071

Chang, Y.-H., & Dubnau, J. (2023). Endogenous retroviruses and TDP-43 proteinopathy form a sustaining feedback driving intercellular spread of Drosophila neurodegeneration. Nature Communications, 14(1), 966. 10.1038/s41467-023-36649-z

Chen, H., Zheng, X., Xiao, D., & Zheng, Y. (2016). Age-associated de-repression of retrotransposons in the *Drosophila* fat body, its potential cause and consequence. Aging Cell, 15(3), 542–552. 10.1111/acel.12465

Danecek, P., Bonfield, J. K., Liddle, J., Marshall, J., Ohan, V., Pollard, M. O., Whitwham, A., Keane, T., McCarthy, S. A., Davies, R. M., & Li, H. (2021). Twelve years of SAMtools and BCFtools. GigaScience, 10(2), giab008. 10.1093/gigascience/giab008

Dobin, A., Davis, C. A., Schlesinger, F., Drenkow, J., Zaleski, C., Jha, S., Batut, P., Chaisson, M., & Gingeras, T. R. (2013). STAR: Ultrafast universal RNA-seq aligner. Bioinformatics, 29(1), 15–21. 10.1093/bioinformatics/bts635

Doherty, J., Sheehan, A. E., Bradshaw, R., Fox, A. N., Lu, T.-Y., & Freeman, M. R. (2014). PI3K Signaling and Stat92E Converge to Modulate Glial Responsiveness to Axonal Injury. PLoS Biology, 12(11), e1001985. 10.1371/journal.pbio.1001985

Eissenberg, J. C., & Elgin, S. C. R. (2014). HP1a: A structural chromosomal protein regulating transcription. Trends in Genetics, 30(3), 103–110. 10.1016/j.tig.2014.01.002

Fergestad, T., Ganetzky, B., & Palladino, M. J. (2006). Neuropathology in Drosophila Membrane Excitability Mutants. Genetics, 172(2), 1031–1042. 10.1534/genetics.105.050625

Freeman, M. R. (2015). *Drosophila*Central Nervous System Glia. Cold Spring Harbor Perspectives in Biology, 7(11), a020552. 10.1101/cshperspect.a020552

Frost, B., Hemberg, M., Lewis, J., & Feany, M. B. (2014). Tau promotes neurodegeneration through global chromatin relaxation. Nature Neuroscience, 17(3), 357–366. 10.1038/nn.3639

Gasior, S. L., Wakeman, T. P., Xu, B., & Deininger, P. L. (2006). The Human LINE-1 Retrotransposon Creates DNA Double-strand Breaks. Journal of Molecular Biology, 357(5), 1383–1393. 10.1016/j.jmb.2006.01.089

Glia move to the foreground. (2024). Nature Neuroscience, 27(8), 1427–1427. 10.1038/s41593-024-01735-y

Gorbunova, V., Seluanov, A., Mita, P., McKerrow, W., Fenyö, D., Boeke, J. D., Linker, S. B., Gage, F. H., Kreiling, J. A., Petrashen, A. P., Woodham, T. A., Taylor, J. R., Helfand, S. L., & Sedivy, J. M. (2021). The role of retrotransposable elements in ageing and age-associated diseases. Nature, 596(7870), 43–53. 10.1038/s41586-021-03542-y

Graham, N. S., & Sharp, D. J. (2019). Understanding neurodegeneration after traumatic brain injury: From mechanisms to clinical trials in dementia. *Journal of Neurology*, Neurosurgery & Psychiatry, 90(11), 1221–1233. 10.1136/jnnp-2017-317557

Greenhalgh, A. D., David, S., & Bennett, F. C. (2020). Immune cell regulation of glia during CNS injury and disease. Nature Reviews Neuroscience, 21(3), 139–152. 10.1038/s41583-020-0263-9

Greeve, I., Kretzschmar, D., Tschäpe, J.-A., Beyn, A., Brellinger, C., Schweizer, M., Nitsch, R. M., & Reifegerste, R. (2004). Age-Dependent Neurodegeneration and Alzheimer-Amyloid Plaque Formation in Transgenic Drosophila. The Journal of Neuroscience, 24(16), 3899. 10.1523/JNEUROSCI.0283-04.2004

Hancks, D. C., & Kazazian, H. H. (2016). Roles for retrotransposon insertions in human disease. Mobile DNA, 7(1), 9. 10.1186/s13100-016-0065-9

Hartmann, G. (2017). Nucleic Acid Immunity. In Advances in Immunology (Vol. 133, pp. 121– 169). Elsevier. 10.1016/bs.ai.2016.11.001

Hu, B., Won, H., Mah, W., Park, R. B., Kassim, B., Spiess, K., Kozlenkov, A., Crowley, C. A., Pochareddy, S., The PsychENCODE Consortium, Ashley-Koch, A. E., Crawford, G. E., Garrett, M. E., Song, L., Safi, A., Johnson, G. D., Wray, G. A., Reddy, T. E., Goes, F. S., … Geschwind, D. H. (2021). Neuronal and glial 3D chromatin architecture informs the cellular etiology of brain disorders. Nature Communications, 12(1), 3968. 10.1038/s41467-021-24243-0

Hu, X., Li, J., Fu, M., Zhao, X., & Wang, W. (2021). The JAK/STAT signaling pathway: From bench to clinic. Signal Transduction and Targeted Therapy, 6(1), 402. 10.1038/s41392-021-00791-1

Hu, Y., Sopko, R., Foos, M., Kelley, C., Flockhart, I., Ammeux, N., Wang, X., Perkins, L., Perrimon, N., & Mohr, S. E. (2013). FlyPrimerBank: An Online Database for *Drosophila melanogaster* Gene Expression Analysis and Knockdown Evaluation of RNAi Reagents. G3: Genes, Genomes, Genetics, 3(9), 1607–1616. 10.1534/g3.113.007021

Ignatiadis, N., & Huber, W. (2021). Covariate powered cross-weighted multiple testing. Journal of the Royal Statistical Society Series B: Statistical Methodology, 83(4), 720– 751. 10.1111/rssb.12411

Ignatiadis, N., Klaus, B., Zaugg, J. B., & Huber, W. (2016). Data-driven hypothesis weighting increases detection power in genome-scale multiple testing. Nature Methods, 13(7), 577–580. 10.1038/nmeth.3885

Jiang, N., Du, G., Tobias, E., Wood, J. G., Whitaker, R., Neretti, N., & Helfand, S. L. (2013). Dietary and genetic effects on age-related loss of gene silencing reveal epigenetic plasticity of chromatin repression during aging. Aging, 5(11), 813–824. 10.18632/aging.100614

Jin, Y., Tam, O. H., Paniagua, E., & Hammell, M. (2015). TEtranscripts: A package for including transposable elements in differential expression analysis of RNA-seq datasets. Bioinformatics, 31(22), 3593–3599. 10.1093/bioinformatics/btv422

Katzenberger, R. J., Chtarbanova, S., Rimkus, S. A., Fischer, J. A., Kaur, G., Seppala, J. M., Swanson, L. C., Zajac, J. E., Ganetzky, B., & Wassarman, D. A. (2015). Death following traumatic brain injury in Drosophila is associated with intestinal barrier dysfunction. eLife, 4, e04790. 10.7554/eLife.04790

Katzenberger, R. J., Ganetzky, B., & Wassarman, D. A. (2016). Age and Diet Affect Genetically Separable Secondary Injuries that Cause Acute Mortality Following Traumatic Brain Injury in Drosophila. G3 Genes|Genomes|Genetics, 6(12), 4151–4166. 10.1534/g3.116.036194

Katzenberger, R. J., Loewen, C. A., Wassarman, D. R., Petersen, A. J., Ganetzky, B., & Wassarman, D. A. (2013). A Drosophila model of closed head traumatic brain injury. Proceedings of the National Academy of Sciences, 110(44), E4152–E4159. 10.1073/pnas.1316895110

Kim, D., Paggi, J. M., Park, C., Bennett, C., & Salzberg, S. L. (2019). Graph-based genome alignment and genotyping with HISAT2 and HISAT-genotype. Nature Biotechnology, 37(8), 907–915. 10.1038/s41587-019-0201-4

Kolde, R. (2025). pheatmap: Pretty Heatmaps. https://github.com/raivokolde/pheatmap

Krug, L., Chatterjee, N., Borges-Monroy, R., Hearn, S., Liao, W.-W., Morrill, K., Prazak, L., Rozhkov, N., Theodorou, D., Hammell, M., & Dubnau, J. (2017). Retrotransposon activation contributes to neurodegeneration in a Drosophila TDP-43 model of ALS. PLOS Genetics, 13(3), e1006635. 10.1371/journal.pgen.1006635

Larson, K., Yan, S.-J., Tsurumi, A., Liu, J., Zhou, J., Gaur, K., Guo, D., Eickbush, T. H., & Li, W. X. (2012a). Heterochromatin Formation Promotes Longevity and Represses Ribosomal RNA Synthesis. PLoS Genetics, 8(1), e1002473. 10.1371/journal.pgen.1002473

Larson, K., Yan, S.-J., Tsurumi, A., Liu, J., Zhou, J., Gaur, K., Guo, D., Eickbush, T. H., & Li, W. X. (2012b). Heterochromatin Formation Promotes Longevity and Represses Ribosomal RNA Synthesis. PLoS Genetics, 8(1), e1002473. 10.1371/journal.pgen.1002473

Li, W., Jin, Y., Prazak, L., Hammell, M., & Dubnau, J. (2012). Transposable Elements in TDP-43-Mediated Neurodegenerative Disorders. PLoS ONE, 7(9), e44099. 10.1371/journal.pone.0044099

Li, W., Prazak, L., Chatterjee, N., Grüninger, S., Krug, L., Theodorou, D., & Dubnau, J. (2013). Activation of transposable elements during aging and neuronal decline in Drosophila. Nature Neuroscience, 16(5), 529–531. 10.1038/nn.3368

Li, W. X. (2008). Canonical and non-canonical JAK–STAT signaling. Trends in Cell Biology, 18(11), 545–551. 10.1016/j.tcb.2008.08.008

Liu, N., Landreh, M., Cao, K., Abe, M., Hendriks, G.-J., Kennerdell, J. R., Zhu, Y., Wang, L.-S., & Bonini, N. M. (2012). The microRNA miR-34 modulates ageing and neurodegeneration in Drosophila. Nature, 482(7386), 519–523. 10.1038/nature10810

Love, M. I., Huber, W., & Anders, S. (2014). Moderated estimation of fold change and dispersion for RNA-seq data with DESeq2. Genome Biology, 15(12), 550. 10.1186/s13059-014-0550-8

Lu, T.-Y., MacDonald, J. M., Neukomm, L. J., Sheehan, A. E., Bradshaw, R., Logan, M. A., & Freeman, M. R. (2017). Axon degeneration induces glial responses through Draper-TRAF4-JNK signalling. Nature Communications, 8(1), 14355. 10.1038/ncomms14355

Lyne, R., Smith, R., Rutherford, K., Wakeling, M., Varley, A., Guillier, F., Janssens, H., Ji, W., Mclaren, P., North, P., Rana, D., Riley, T., Sullivan, J., Watkins, X., Woodbridge, M., Lilley, K., Russell, S., Ashburner, M., Mizuguchi, K., & Micklem, G. (2007). FlyMine: An integrated database for Drosophila and Anopheles genomics. Genome Biology, 8(7), R129. 10.1186/gb-2007-87-r129

Martin-Blanco, E., Gampel, A., Ring, J., Virdee, K., Kirov, N., Tolkovsky, A. M., & Martinez-Arias, A. (1998). Puckered encodes a phosphatase that mediates a feedback loop regulating JNK activity during dorsal closure in Drosophila. Genes & Development, 12(4), 557–570. 10.1101/gad.12.4.557

Ochoa, E., Ramirez, P., Gonzalez, E., De Mange, J., Ray, W. J., Bieniek, K. F., & Frost, B. (2023). Pathogenic tau–induced transposable element–derived dsRNA drives neuroinflammation. Science Advances, 9(1), eabq5423. 10.1126/sciadv.abq5423

Osterwalder, T., Yoon, K. S., White, B. H., & Keshishian, H. (2001). A conditional tissue-specific transgene expression system using inducible GAL4. Proceedings of the National Academy of Sciences, 98(22), 12596–12601. 10.1073/pnas.221303298

Ousman, S. S., & Kubes, P. (2012). Immune surveillance in the central nervous system. Nature Neuroscience, 15(8), 1096–1101. 10.1038/nn.3161

Perlegos, A. E., Byrns, C. N., & Bonini, N. M. (2024). Cell type-specific regulation of M^6^ A modified RNAS in the aging *Drosophila* brain. Aging Cell, 23(3), e14076. 10.1111/acel.14076

Petruccelli, E., Brown, T., Waterman, A., Ledru, N., & Kaun, K. R. (2020). Alcohol Causes Lasting Differential Transcription in Drosophila Mushroom Body Neurons (p. 6395585 Bytes) [Graphic]. GSA Journals. 10.25386/GENETICS.11929458

Pindyurin, A. V., Ilyin, A. A., Ivankin, A. V., Tselebrovsky, M. V., Nenasheva, V. V., Mikhaleva, E. A., Pagie, L., Van Steensel, B., & Shevelyov, Y. Y. (2018). The large fraction of heterochromatin in Drosophila neurons is bound by both B-type lamin and HP1a. Epigenetics & Chromatin, 11(1), 65. 10.1186/s13072-018-0235-8

Putri, G. H., Anders, S., Pyl, P. T., Pimanda, J. E., & Zanini, F. (2022). Analysing high-throughput sequencing data in Python with HTSeq 2.0. Bioinformatics, 38(10), 2943–2945. 10.1093/bioinformatics/btac166

Rajan, A., & Perrimon, N. (2012). Drosophila Cytokine Unpaired 2 Regulates Physiological Homeostasis by Remotely Controlling Insulin Secretion. Cell, 151(1), 123–137. 10.1016/j.cell.2012.08.019

Raji, J. I., & Potter, C. J. (2021). The number of neurons in Drosophila and mosquito brains. PLOS ONE, 16(5), e0250381. 10.1371/journal.pone.0250381

Ratner, S. W., Fetchko, M., Mathivanan, A. S., Kelly, S. E., Gupta, S., & Barber, A. F. (2024). dTBI2: A Calibrated, Tunable Device for Administering Traumatic Brain Injury in Drosophila. Current Protocols, 4(3), e996. 10.1002/cpz1.996

Riddle, N. C., Minoda, A., Kharchenko, P. V., Alekseyenko, A. A., Schwartz, Y. B., Tolstorukov, M. Y., Gorchakov, A. A., Jaffe, J. D., Kennedy, C., Linder-Basso, D., Peach, S. E., Shanower, G., Zheng, H., Kuroda, M. I., Pirrotta, V., Park, P. J., Elgin, S. C. R., & Karpen, G. H. (2011). Plasticity in patterns of histone modifications and chromosomal proteins in *Drosophila* heterochromatin. Genome Research, 21(2), 147–163. 10.1101/gr.110098.110

Rigal, J., Martin Anduaga, A., Bitman, E., Rivellese, E., Kadener, S., & Marr, M. T. (2022). Artificially stimulating retrotransposon activity increases mortality and accelerates a subset of aging phenotypes in Drosophila. eLife, 11, e80169. 10.7554/eLife.80169

Risso, D., Ngai, J., Speed, T. P., & Dudoit, S. (2014). Normalization of RNA-seq data using factor analysis of control genes or samples. Nature Biotechnology, 32(9), 896–902. 10.1038/nbt.2931

Roman, G., Endo, K., Zong, L., & Davis, R. L. (2001). P{Switch}, a system for spatial and temporal control of gene expression in *Drosophila melanogaster*. Proceedings of the National Academy of Sciences, 98(22), 12602–12607. 10.1073/pnas.221303998

Saikumar, J., & Bonini, N. M. (2021). Synergistic effects of brain injury and aging: Common mechanisms of proteostatic dysfunction. Trends in Neurosciences, 44(9), 728–740. 10.1016/j.tins.2021.06.003

Saikumar, J., Byrns, C. N., Hemphill, M., Meaney, D. F., & Bonini, N. M. (2020). Dynamic neural and glial responses of a head-specific model for traumatic brain injury in *Drosophila*. Proceedings of the National Academy of Sciences, 117(29), 17269–17277. 10.1073/pnas.2003909117

Saikumar, J., Kim, J., Byrns, C. N., Hemphill, M., Meaney, D. F., & Bonini, N. M. (2021). Inducing different severities of traumatic brain injury in Drosophila using a piezoelectric actuator. Nature Protocols, 16(1), 263–282. 10.1038/s41596-020-00415-y

Schneider, B. K. (n.d.). Expression of retrotransposons contributes to aging in Drosophila.

Schoelz, J. M., & Riddle, N. C. (2022). Functions of HP1 proteins in transcriptional regulation. Epigenetics & Chromatin, 15(1), 14. 10.1186/s13072-022-00453-8

Sheng, L., Shields, E. J., Gospocic, J., Sorida, M., Ju, L., Byrns, C. N., Carranza, F., Berger, S. L., Bonini, N., & Bonasio, R. (2023). Ensheathing glia promote increased lifespan and healthy brain aging. Aging Cell, 22(5), e13803. 10.1111/acel.13803

Shi, S., Calhoun, H. C., Xia, F., Li, J., Le, L., & Li, W. X. (2006). JAK signaling globally counteracts heterochromatic gene silencing. Nature Genetics, 38(9), 1071–1076. 10.1038/ng1860

Shi, S., Larson, K., Guo, D., Lim, S. J., Dutta, P., Yan, S.-J., & Li, W. X. (2008). Drosophila STAT is required for directly maintaining HP1 localization and heterochromatin stability. Nature Cell Biology, 10(4), 489–496. 10.1038/ncb1713

Smith, D. H., Johnson, V. E., & Stewart, W. (2013). Chronic neuropathologies of single and repetitive TBI: Substrates of dementia? Nature Reviews Neurology, 9(4), 211–221. 10.1038/nrneurol.2013.29

Song, Y., Yang, J., Law, A. D., Hendrix, D. A., Kretzschmar, D., Robinson, M., & Giebultowicz, J. M. (2022). Age-dependent effects of blue light exposure on lifespan, neurodegeneration, and mitochondria physiology in Drosophila melanogaster. Npj Aging, 8(1), 11. 10.1038/s41514-022-00092-z

Srinivasan, A. R., Tran, T. T., & Bonini, N. M. (2022). Loss of *miR-34* in *Drosophila* dysregulates protein translation and protein turnover in the aging brain. Aging Cell, 21(3), e13559. 10.1111/acel.13559

Stephens, M. (2016). False discovery rates: A new deal. Biostatistics, kxw041. 10.1093/biostatistics/kxw041

Sun, W., Samimi, H., Gamez, M., Zare, H., & Frost, B. (2018). Pathogenic tau-induced piRNA depletion promotes neuronal death through transposable element dysregulation in neurodegenerative tauopathies. Nature Neuroscience, 21(8), 1038–1048. 10.1038/s41593-018-0194-1

Supek, F., Bošnjak, M., Škunca, N., & Šmuc, T. (2011). REVIGO Summarizes and Visualizes Long Lists of Gene Ontology Terms. PLoS ONE, 6(7), e21800. 10.1371/journal.pone.0021800

Swanson, L. C., Rimkus, S. A., Ganetzky, B., & Wassarman, D. A. (2020). Loss of the Antimicrobial Peptide Metchnikowin Protects Against Traumatic Brain Injury Outcomes in Drosophila melanogaster. G3 Genes|Genomes|Genetics, 10(9), 3109–3119. 10.1534/g3.120.401377

Swanson, L. C., Trujillo, E. A., Thiede, G. H., Katzenberger, R. J., Shishkova, E., Coon, J. J., Ganetzky, B., & Wassarman, D. A. (2020). Survival Following Traumatic Brain Injury in Drosophila Is Increased by Heterozygosity for a Mutation of the NF-κB Innate Immune Response Transcription Factor Relish. Genetics, 216(4), 1117–1136. 10.1534/genetics.120.303776

Wilson, A., Periandri, E. M., Sievers, M., & Petruccelli, E. (2023). *Drosophila* Stat92E Signaling Following Pre-exposure to Ethanol. Neuroscience Insights, 18, 26331055221146755. 10.1177/26331055221146755

Wood, J. G., Hillenmeyer, S., Lawrence, C., Chang, C., Hosier, S., Lightfoot, W., Mukherjee, E., Jiang, N., Schorl, C., Brodsky, A. S., Neretti, N., & Helfand, S. L. (2010). Chromatin remodeling in the aging genome of Drosophila. Aging Cell, 9(6), 971–978. 10.1111/j.1474-9726.2010.00624.x

Wood, J. G., Jones, B. C., Jiang, N., Chang, C., Hosier, S., Wickremesinghe, P., Garcia, M., Hartnett, D. A., Burhenn, L., Neretti, N., & Helfand, S. L. (2016). Chromatin-modifying genetic interventions suppress age-associated transposable element activation and extend life span in *Drosophila*. Proceedings of the National Academy of Sciences, 113(40), 11277–11282. 10.1073/pnas.1604621113

Yang, N., Srivastav, S. P., Rahman, R., Ma, Q., Dayama, G., Li, S., Chinen, M., Lei, E. P., Rosbash, M., & Lau, N. C. (2022). Transposable element landscapes in aging Drosophila. PLOS Genetics, 18(3), e1010024. 10.1371/journal.pgen.1010024

